# Kidney Proteome Changes Associated with Late Radiation Effects and Kidney Disease in Nonhuman Primates

**DOI:** 10.64898/2026.12.19.775262

**Authors:** Jordan B. Burton, Christina D. King, George Schaaf, J. Mark Cline, Eric Goetzman, Ellen E. Quillen, Jamie N. Justice, Sunder Sims-Lucas, Birgit Schilling

## Abstract

Chronic kidney disease following ionizing radiation exposure is a well-recognized late effect in both humans and nonhuman primates (NHP), yet the molecular changes associated with renal resilience versus kidney disease remain poorly understood. We performed proteomic analyses investigating kidney cortex and medulla from 38 rhesus macaques (*Macaca mulatta*) of the Wake Forest Radiation Late Effects Cohort (RLEC), stratified into multiple groups focusing on irradiated animals that developed kidney disease (IR KD, n=15) and irradiated animals that remained healthy (IR, n=14). Comparing IR KD to IR animals the cortex showed predominantly upregulated proteins, consistent with inflammatory and fibrotic remodeling, while the medulla showed a selective loss of metabolic enzymes, indicating potentially impaired metabolic capacity. Resilient animals preserved a cluster of eight peroxisomal enzymes in the medulla including HAO2, HACL1, ACOX2, DAO, and NUDT7 that were significantly decreased in IR KD animals. A second medullary cluster encompassed amino acid catabolism and nitrogen metabolism that was decreased in IR KD animals. Loss of peroxisomal fatty acid oxidation and amino acid catabolism in renal medulla was the most prominent molecular signature distinguishing irradiated Kidney Disease animals (IR KD) from their resilient counterpart, and that may indicate pathways for further investigation.

## Introduction

Accelerated aging models are crucial for understanding the mechanisms underlying the development of or resilience to age-related diseases, particularly in the context of renal health. Among various models, radiation exposure offers a unique window into the accelerated accumulation of senescent cells^1, 2^, a key factor in biological aging. Cellular senescence, the response of cells in stable cell cycle arrest and phenotypic variations, is increasingly recognized as a significant contributor to biological aging and the genesis of age-related diseases^3^. Senescent cells accumulate in an array of tissues as aging progresses, driven by continuous DNA and macromolecular damage incited by external stressors such as DNA damage or mitochondrial dysfunction^4, 5^. While cellular senescence may also serve an important protective role in tumor suppression, an overaccumulation of senescent cells leads to deleterious effects. The multifaceted senescence-associated secretory phenotype (SASP) disrupts tissue microenvironments through changes in extracellular matrix (ECM) organization and stiffness^6^. Although the impact of acute radiation exposure is thoroughly studied, the long-term effects on kidney function remain relatively understudied.

This study shifts the focus from the traditional perspective of investigating immediate consequences of radiation-induced damage to a broader view of accelerated aging in the kidney. The kidney is particularly vulnerable to aging processes, with senescence-driven deterioration leading to fibrosis, inflammation, and dysfunction^7^. Previous investigations using rodent models indicated an increase in renal cellular senescence following targeted kidney irradiation^8^ and in acute kidney injury^9^. The comprehensive late effects of ionizing radiation exposure (IR) on kidney function remain poorly understood, and novel insights into late-effect IR kidney-specific molecular changes could illuminate pathways of kidney disease or resilience with age. These questions are clinically relevant for survivors of radiation exposure, as observational studies report an elevated risk of kidney dysfunction in atomic bomb survivors and post-radiotherapy patients even decades following exposure^10, 11^. In nonhuman primates, radiation exposure causes both acute and chronic kidney injury^12^, and kidney disease is among the chronic conditions that accumulate years after total-body irradiation in the Wake Forest cohort^13^.

The renal cortex and medulla are affected by kidney dysfunction through distinct mechanisms. The renal cortex is primarily responsible for filtering blood through the glomeruli and initiating urine formation, receiving a significant portion of the kidney’s blood supply essential for maintaining the glomerular filtration rate (GFR) and overall kidney function. The kidney contains a high density of peroxisomes^14^ and mitochondria, particularly in the proximal tubules, which are crucial for ATP production and electrolyte transport. Peroxisomes are most numerous in the S3 segment of the proximal tubule, which terminates in the outer medulla and is highly vulnerable to kidney damage^14^. In the cortex, aging is associated with structural changes such as glomerulosclerosis, which impairs filtration capacity, and increased globally sclerotic glomeruli exacerbated by hypertension^15^. Age-related changes in metabolic and signaling pathways, including altered expression and activity of G-proteins, MAP kinases, and tyrosine kinases, further affect renal tubular and vascular function^16^.

In contrast, the renal medulla plays a critical role in concentrating urine by creating the high osmolarity gradient necessary for water reabsorption and maintaining body fluid balance. Medullary cells are adapted to function in low oxygen environments. In the medulla, aging impacts gene expression and epigenetic patterns crucial for its function, potentially affecting its vulnerability to injury^17^. The distinct roles and vulnerabilities of the renal cortex and medulla make it essential to study both tissue regions separately to fully understand the molecular pathways underpinning kidney function in renal aging and disease.

In this study, we investigated the Wake Forest University School of Medicine (WFUSM) Non-Human Primate (NHP) Radiation Late Effects Cohort (RLEC) to measure the tissue proteome in cohorts stratified by IR exposure history and the extent of late-life kidney dysfunction. The RLEC is a unique national resource consisting of over 250 rhesus macaques (*M. mulatta*) that were exposed to single whole-body ionizing radiation doses ranging from 1.1 to 8.5 Gy or partial body exposures up to 10.75 Gy^18^. These animals are followed long-term, up to 15 years post-IR to date, to characterize the late effects of ionizing radiation. Annual examinations include clinical assessments, imaging (ultrasound, CT, MRI), and clinical pathology (for details regarding the cohort at WFUSM, see methods)

Our study leverages the RLEC to evaluate the late effects of total body IR and age in the kidney cortex and medulla. To account for survival bias, this analysis was restricted to animals that lived at least 6 years after radiation exposure, and age at death, radiation dose, and sex were balanced between the groups to minimize confounding variables. Our quantitative proteomic workflow employs comprehensive data-independent acquisition mass spectrometry (DIA-MS) ^19–21^ to quantify protein abundance changes between irradiated NHPs that developed kidney disease (IR KD) and those that did not (IR). A key anatomical advantage of this NHP model is the large kidney size of *Macaca mulatta* (∼30-40 g), which uniquely permits clean surgical dissection of the cortex and medulla as separate proteomic samples and subsequent separate studies, a resolution not feasible in rodent models where the entire kidney (∼0.2 g) is typically analyzed as a single compartment. This compartment-specific resolution in the NHP was important to the present findings, as the emerging metabolic signatures were most pronounced in the medulla and might have been diluted in whole-kidney proteomics.

## Results

### Study Cohort and Proteomic Landscape

The molecular processes that underlie kidney disease or resilience with age in the cortex and medulla are complex and important due to the distinct physiological roles and varying responses to kidney damage in each compartment (Figure 1). In this study, we investigated kidney tissues from 38 NHPs (*Macaca mulatta*) that were exposed to total body irradiation (IR) or served as non-irradiated controls (Supplementary Table S1). The harvested NHP kidneys were categorized into four groups: i) **Irradiated with Kidney Disease (IR KD, n = 15)**, ii) **Irradiated with no Kidney Disease (IR, n = 14)**, iii) Control with Kidney Disease (KD, n = 5), and iv) Control with no Kidney Disease (CTL, n = 4). The distribution of animals across the four groups, including mean age, mean radiation dose, and mean blood urea nitrogen (BUN) and creatinine values, is displayed in Table 1. Animals with kidney disease were selected on the basis of a clinical diagnosis from greater than 50% loss of renal volume on imaging, or elevated BUN (greater than 30 mg/dL), and/or creatinine (greater than 1.1 mg/dL). This study focuses primarily on the comparison of NHPs with **Irradiated Kidney Disease (IR KD, n = 15)** to **Irradiated NHPs that did not develop Kidney Disease (IR, n = 14)** to identify renal resilience factors. Pairwise quantitative proteomic comparisons for the irradiated cohorts (primary focus) and the additional non-irradiated groups are provided in Supplementary Tables S2 and S3 and Supplementary Tables S6 and S7, respectively.

**Figure 1.**
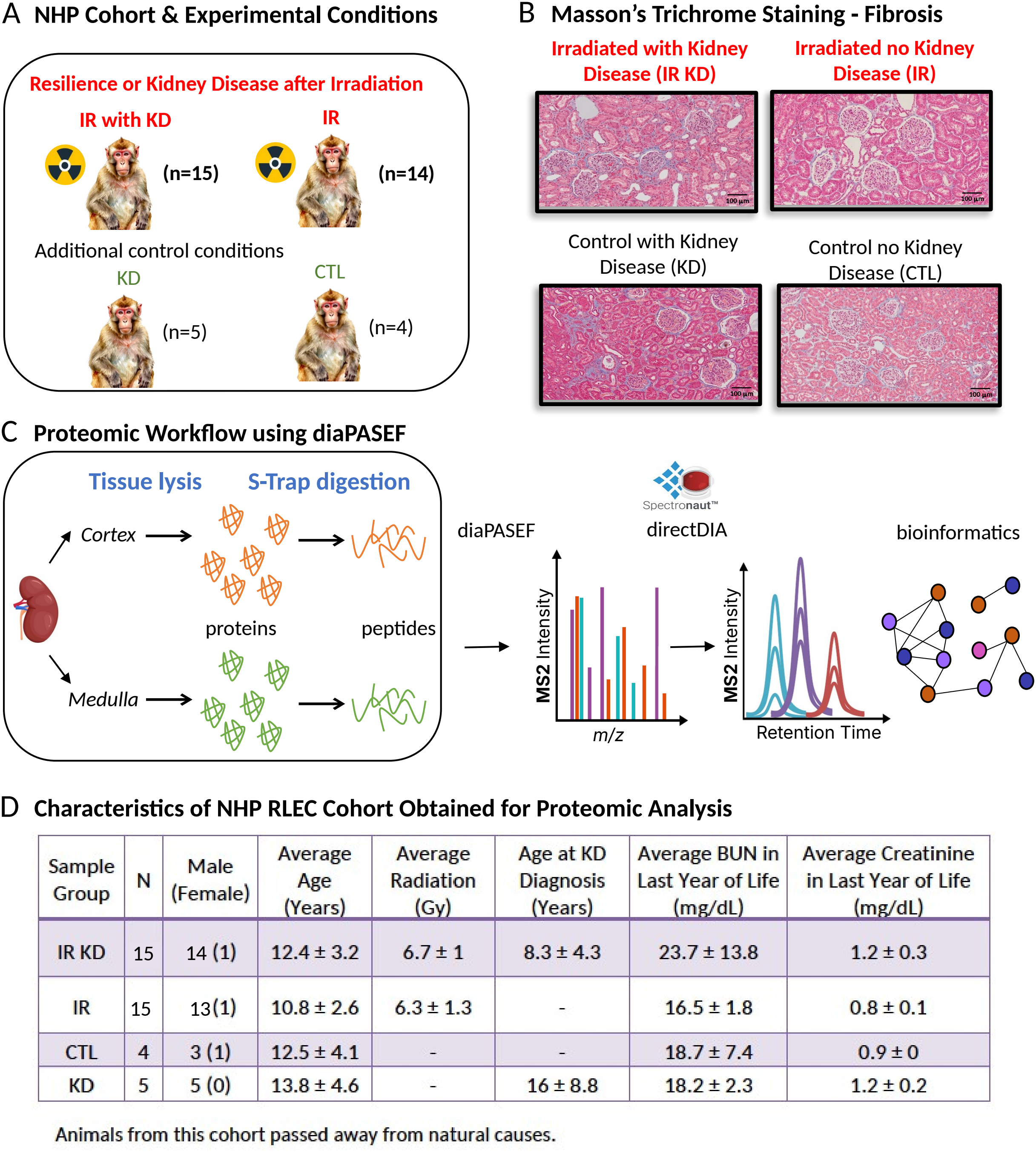
Study design and proteomic workflow. (A) Schematic showing the four animal groups: primary cohort groups to determine resilience IR KD (n = 15) and IR (n = 14), plus additional control groups KD (n = 5) and CTL (n = 4), from the Wake Forest RLEC; irradiated animals received 6-7 Gy whole-body ionizing radiation 7-10 years prior to tissue collection. (B) Representative histology images of renal cortex by study group. (C) Schematic of the diaPASEF proteomic workflow from tissue collection through protein quantification and bioinformatic processing. (D) Characteristics of NHP RLEC Cohort Obtained for Proteomic Analysis.

### Proteomic Analysis Workflow and Quantification

We employed a modern quantitative mass spectrometric workflow using data-independent acquisition with parallel accumulation-serial fragmentation (diaPASEF) ^22^ to quantify both the renal cortex and medulla proteomes (Figure 1). Raw data were processed using spectral library-free data quantification (directDIA) ^23^. Accurate MS2-based protein analysis identified and quantified 7,726 and 7,475 *M. mulatta* protein groups in the kidney cortex (Supplementary Table S2) and medulla (Supplementary Table S3), respectively, with at least two unique peptides identified. More than 96% of identified protein groups carry gene name annotations, reflecting the greater than 93% amino acid sequence identity between *M. mulatta* and *Homo sapiens* proteomes. Partial least squares discriminant analysis (PLS-DA) showed proteomic separation between IR KD and IR groups in both cortex (Component 1: 15% explained variance) and medulla (Component 1: 11% explained variance) (Supplementary Figure S1). A significance threshold of |Log2(Fold Change)|≥0.58 and q-value ≤0.01 was applied for all pairwise comparisons.

### Proteomic Landscape of Radiation-Associated Kidney Disease in Cortex and Medulla

Comparing kidneys from irradiated NHPs that developed kidney disease (IR KD) to kidneys from irradiated NHPs that remained kidney-healthy (IR) revealed a regional asymmetry between cortex and medulla (Figure 2). <u>In the renal cortex</u>, comparing IR KD vs IR, 231 proteins were significantly altered (169 upregulated, 62 downregulated), consistent with <u>inflammatory and fibrotic remodeling</u> as the dominant response in IR KD animals. <u>In the renal medulla</u>, comparing IR KD vs IR, 170 proteins were significantly altered (95 upregulated, 75 downregulated), consistent with <u>metabolic remodeling</u> together with inflammatory activation. This directional contrast between sub-tissue compartments, the predominant upregulation in the cortex and the larger proportion of downregulated metabolic proteins in the medulla (44% of significantly altered proteins in the medulla versus 27% in the cortex), represents the foundational observation motivating the biological interpretation in the sections below. All significantly changing proteins are provided in Supplementary Table S2C (cortex) and Supplementary Table S3C (medulla). Additional pairwise comparisons involving the non-irradiated groups are provided in Supplementary Figure S2 and Supplementary Tables S6 and S7. In brief, comparison of non-irradiated kidney disease (KD vs CTL) and irradiation alone (IR vs CTL) with controls revealed distinct proteomic signatures, such as ECM remodeling and immune activation in the former, and increased lipid handling and acute-phase proteins in the latter, neither of which recapitulated the peroxisomal and nitrogen metabolic remodeling and potential remodeling observed in the combined condition (IR KD). In the cortex, 37 proteins were significantly altered in the same direction in both IR KD vs IR and KD vs CTL, defining a common kidney disease signature independent of irradiation (Supplementary Figure S4; Supplementary Table S8). This common cortical signature was dominated by ECM and fibrosis proteins (POSTN, VCAN, FN1, TNC, FBN1, COL15A1, PCOLCE, LTBP4, MMP2, and TGM2) and innate immune proteins (S100A9, MPO, CAMP, BPI, and the mast cell carboxypeptidase CPA3), together with renin (REN). In contrast, only seven proteins changed concordantly in both comparisons in the medulla, none of them peroxisomal or amino acid metabolic enzymes (Supplementary Table S8), suggesting that the medullary metabolic signature of IR KD animals is specific to radiation-associated kidney disease. Conversely, proteins altered only in IR KD vs IR included, in the cortex, decreases of proximal tubule metabolic and transport proteins (CPS1, SLC34A3, SLC2A2, MME, SLC22A12, and ASS1) and of the peroxisomal enzymes HACL1, ACAA1, and AMACR, and, in the medulla, decreases of the peroxisomal and amino acid metabolic enzymes HAO2, HACL1, ACOX2, DAO, DDO, AOC1, CPS1, AGXT, and HAAO, none of which were significantly altered in KD vs CTL (Supplementary Table S8). Irradiation was further associated with a persistent increase of acute-phase and ketogenic proteins that was shared by all irradiated animals irrespective of kidney outcome. Lipopolysaccharide-binding protein (LBP; Log²FC IR vs CTL, cortex = +1.63, medulla = +2.01), leucine-rich alpha-2-glycoprotein 1 (LRG1; cortex = +1.35, medulla = +1.80), and the mitochondrial ketogenic enzyme 3-hydroxy-3-methylglutaryl-CoA synthase 2 (HMGCS2; cortex = +1.14, medulla = +1.77) were increased to a similar extent in IR and IR KD animals relative to controls and did not differ between IR KD and IR animals (Supplementary Tables S6 and S7).

**Figure 2.**
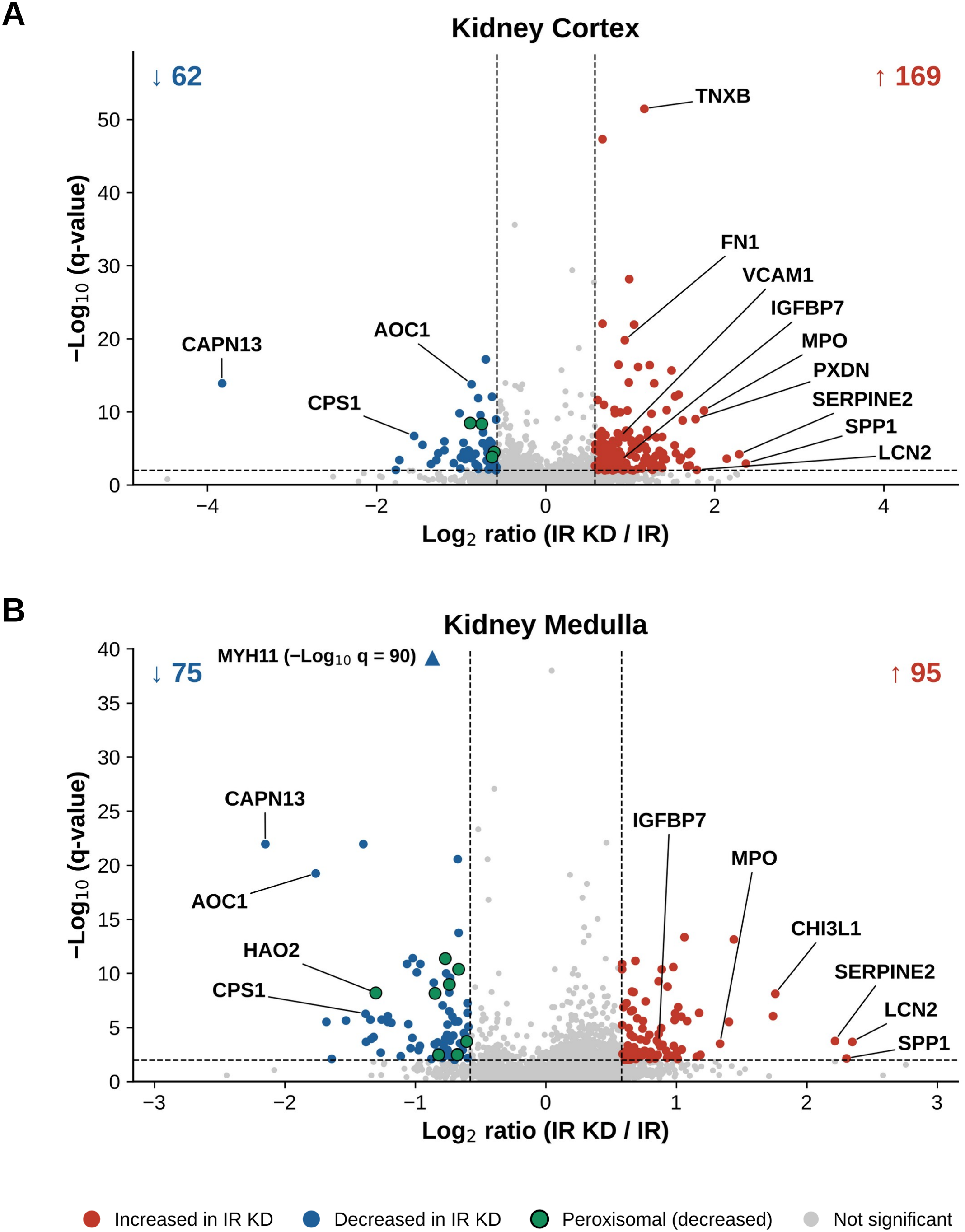
Proteomic landscape of radiation-associated kidney disease. Volcano plots showing significantly altered proteins (|Log_2_FC| ≥ 0.58, q ≤ 0.01) comparing IR KD to IR in the renal cortex (A, 169 upregulated in red, 62 downregulated in blue) and renal medulla (B, 95 upregulated, 75 downregulated). Significantly decreased peroxisomal proteins are highlighted in green.

### Peroxisomal Metabolism is Decreased in the Medulla of Irradiated Kidney-diseased Animals and is Preserved in Resilient Animals

A key observation of this study was the preservation of peroxisomal fatty acid oxidation enzymes in the renal medulla of irradiated NHPs that remained kidney-healthy (IR), and their significant depletion in irradiated Kidney-diseased animals (IR KD) (Figure 3A). A coordinated cluster of eight peroxisomal proteins was significantly downregulated in the medulla of IR KD animals relative to IR animals: (S)-2-hydroxy-acid oxidase (HAO2, Log2FC = −1.30, q = 6.3×10^−9^), 2-hydroxyacyl-CoA lyase 1 (HACL1, Log2FC = −0.85, q = 7.0×10^−9^), acyl-CoA oxidase 2 (ACOX2, Log2FC = −0.77, q = 4.1×10^−1^^2^), D-amino-acid oxidase (DAO, Log2FC = −0.82, q = 3.3×10^−3^), D-aspartate oxidase (DDO, Log2FC = −0.68, q ≤ 0.01), nudix hydrolase 7 (NUDT7, Log^2^FC = −0.68, q ≤ 0.01), 3-ketoacyl-CoA thiolase (ACAA1, Log2FC = −0.67, q ≤ 0.001), and acyl-CoA thioesterase 8 (ACOT8, Log2FC = −0.61, q ≤ 0.001). These proteins include core enzymes of peroxisomal α- and β-oxidation (HACL1, ACOX2, ACAA1) responsible for degrading very long-chain and branched-chain fatty acids, together with peroxisomal oxidases (HAO2, DAO, DDO). Their coordinated decrease in IR KD animals suggests reduced peroxisomal fatty acid oxidation capacity, most pronounced in the renal medulla, in radiation-associated kidney disease. In the cortex, HACL1 and ACAA1 were also decreased, together with alpha-methylacyl-CoA racemase (AMACR) and the peroxisomal membrane protein PEX14, indicating a smaller peroxisomal component in this compartment.

**Figure 3.**
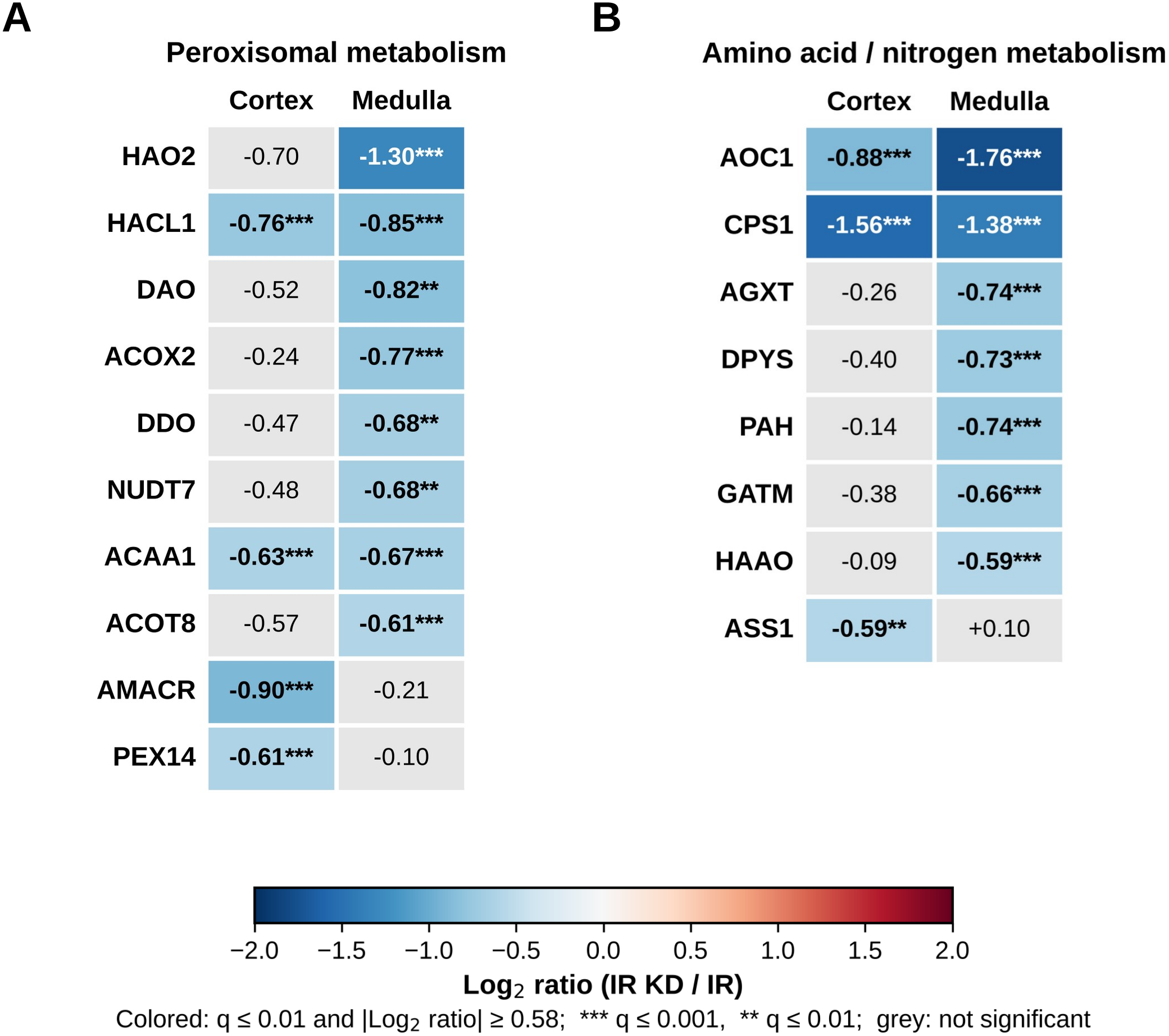
Peroxisomal and amino acid metabolic protein clusters associated with medullary resilience. (A) Heatmap of ten peroxisomal proteins significantly depleted in the renal medulla (HAO2, HACL1, DAO, ACOX2, DDO, NUDT7, ACAA1, ACOT8) and/or cortex (HACL1, ACAA1, AMACR, PEX14) of IR KD animals (IR KD vs IR). (B) Heatmap of eight amino acid catabolism and nitrogen metabolism proteins decreased in the renal medulla (AOC1, CPS1, AGXT, DPYS, PAH, GATM, HAAO) and/or cortex (AOC1, CPS1, ASS1) of IR KD animals. Both clusters are predominantly medullary; cortex values are shown for comparison. Colored cells indicate significance (|Log_2_FC| ≥ 0.58, q ≤ 0.01); ** q ≤ 0.01, *** q ≤ 0.001; gray cells are not significant.

The medullary predominance of this signature may be biologically relevant. Peroxisomes are most abundant in the S3 segment of the proximal tubule, which terminates in the outer medulla and represents the segment most vulnerable to ischemic and metabolic injury. The large kidney size of *Macaca mulatta* permitted clean surgical dissection of cortex and medulla as separate proteomic sample inputs, a separation that typically is not feasible in rodent models (specifically in mice). Had we analyzed whole kidney tissue, the medullary peroxisomal signal might have been diluted by the cortical proteome and may not have achieved significance. This anatomical advantage of the NHP model was thus important for detecting the main signature of this study.

A second medullary cluster encompassing amino acid catabolism and nitrogen metabolism was also decreased in IR KD animals (Figure 3B): amine oxidase copper-containing 1 (AOC1, Log2FC = −1.76, q = 5.9×10^−20^), carbamoyl-phosphate synthase 1 (CPS1, Log2FC = −1.38, q = 5.3×10^−7^), alanine-glyoxylate aminotransferase (AGXT, Log2FC = −0.74, q = 1.1×10^−9^), and 3-hydroxyanthranilate 3,4-dioxygenase (HAAO, Log2FC = −0.59, q = 8.5×10^−6^), together with dihydropyrimidinase (DPYS), phenylalanine hydroxylase (PAH), and glycine amidinotransferase (GATM). The decrease of AGXT is of potential clinical relevance: AGXT is the enzyme whose deficiency causes primary hyperoxaluria type 1, leading to oxalate accumulation and nephropathy^24^. Its decrease in IR KD animals could be associated with glyoxylate accumulation, which was not measured in this study. The decrease of HAAO may indicate kynurenine pathway dysregulation and NAD depletion, which have been linked to acute kidney injury^25^ and age-related renal decline. Together, these two medullary clusters describe a metabolic remodeling signature, potentially suggesting impaired metabolic capacity that were prevalent in diseased (IR KD) animals in contrast to resilient (IR) animals.

### Kidney Disease is Associated with ECM Remodeling and SASP Activation Across Both Compartments

In kidneys from IR KD animals, the cortex showed predominantly upregulated proteins consistent with fibrosis, extracellular matrix remodeling, and senescence-associated secretory phenotype (SASP) activation (Figure 4A). ECM-related proteins significantly elevated in the cortex of IR KD animals included alpha-crystallin B chain (CRYAB), myeloperoxidase (MPO), peroxidasin (PXDN), osteopontin (SPP1), glia-derived nexin (SERPINE2), periostin (POSTN), tenascin-C (TNC), fibronectin (FN1), and angiotensinogen (AGT). Insulin-like growth factor-binding protein 7 (IGFBP7) was significantly elevated in the cortex and medulla of IR KD animals (cortex Log2FC = +0.88, q = 5.3×10^−4^; medulla Log2FC = +0.87, q = 3.2×10^−4^). IGFBP7 is a validated biomarker of acute kidney injury^26^, measured clinically by the FDA-cleared NephroCheck assay^27^, relating the tissue proteomic signature to a clinically used marker. Lipocalin-2 (LCN2, also known as NGAL), an established early biomarker of acute kidney injury^28^, was increased in both the cortex (Log2FC = +1.79) and the medulla (Log2FC = +2.35). Vascular cell adhesion molecule 1 (VCAM1), a marker of proximal tubule cells that fail to repair after injury^29, 30^, was increased in the cortex (Log2FC = +0.87, q = 3.4×10^−7^).

**Figure 4.**
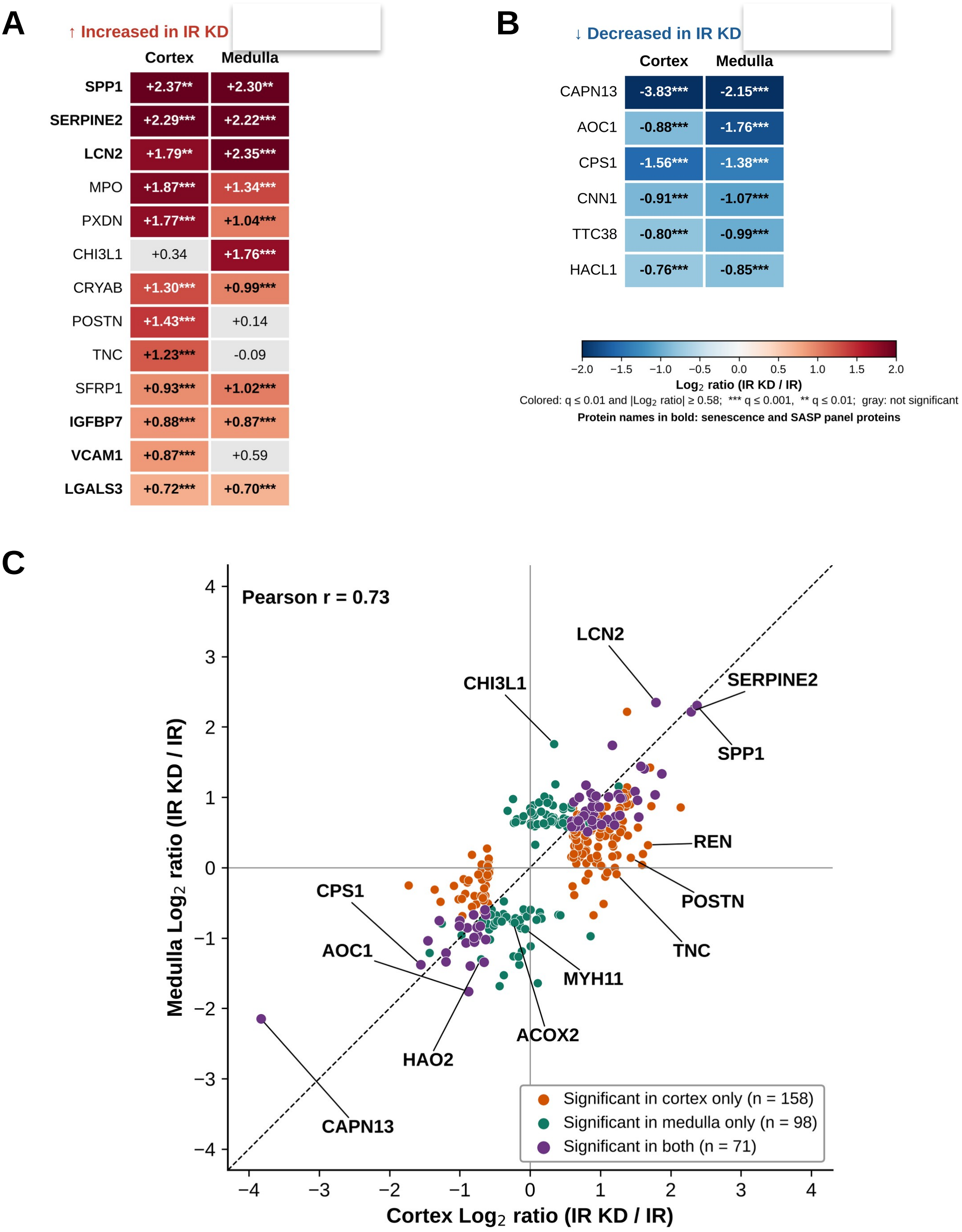
ECM remodeling and SASP activation in IR KD kidneys. Heatmaps of ECM, SASP, and injury-associated proteins increased in IR KD compared to IR animals (A, kidney disease) and of proteins decreased in IR KD animals (B, resilience) in the renal cortex and medulla. Colored cells indicate significance (|Log_2_FC| ≥ 0.58, q ≤ 0.01); gray cells are not significant. Protein names in bold indicate senescence and SASP panel proteins. (C) Comparison of Log_2_FC (IR KD / IR) between cortex and medulla for all proteins significantly altered in at least one compartment, colored by significance in the cortex only (n = 158), the medulla only (n = 98), or both (n = 71); the dashed line indicates identity. Key disease-associated markers include SPP1, SERPINE2, LCN2, MPO, PXDN, CRYAB, IGFBP7, and VCAM1.

The increased activity in ECM assembly, signaling, and organization may reflect tissue remodeling or fibrosis commonly associated with chronic kidney disease^31^. Fibrosis involves the excessive deposition of extracellular matrix components, primarily driven by activated myofibroblasts, leading to tissue scarring and functional impairment^32^. The observed upregulation of ECM and SASP proteins in the cortex of IR KD animals aligns with the common pathological hallmark of chronic kidney diseases, where fibrosis is a critical factor leading to progressive loss of kidney function^33^. The increased ECM remodeling may reflect tissue fibrosis commonly associated with chronic kidney disease. Fibrosis is also a common underlying pathology in many chronic diseases observed across the RLEC cohort (personal communication, WFUSM collaborators).

In the medulla of IR KD animals, fewer ECM proteins were significantly altered compared to the cortex (Figure 4A). CRYAB, PXDN, MPO, LCN2, SPP1, SERPINE2, and chitinase-3-like protein 1 (CHI3L1) were elevated with kidney disease in the medulla, while the most distinctive medullary signal was the downregulation of metabolic machinery as described above. The cortical response is predominantly upregulatory (ECM and SASP activation), while the medullary response combines inflammatory activation with metabolic remodeling (Figure 4B), consistent with the regional asymmetry identified in the primary comparison. Using a curated panel of 117 senescence and SASP-associated proteins compiled from the SASP Atlas^34^ and the SenMayo gene set^35^, 72 proteins were detected, of which 13 in the cortex and 11 in the medulla were significantly increased in IR KD compared to IR animals, and none were decreased (Supplementary Figure S5). These comprised secreted SASP factors (SPP1, SERPINE2, LCN2, TIMP1, CCN2, IGFBP7, IGFBP2, angiogenin (ANG), MMP2, FN1, and VCAM1), the lysosomal cathepsins CTSB and CTSD, galectin-3 (LGALS3), and L-plastin (LCP1). In contrast, the canonical cell cycle arrest markers p16 (CDKN2A) and p21 (CDKN1A) were not detected, and senescence-associated beta-galactosidase (GLB1) and lamin B1 (LMNB1) were unchanged, consistent with a SASP-like secretory and lysosomal signature in kidneys of IR KD animals. Because many of these proteins are also produced by inflammatory and injured cells, this signature does not by itself indicate the presence of senescent cells.

### Shared Proteins Across Cortex and Medulla Define a Core Disease Signature

To identify proteins altered across both kidney compartments, we determined the overlap of significantly changed proteins (IR KD versus IR) between the cortex and medulla (Figure 5). Seventy-one proteins were significantly altered in both tissues, defining a cross-regional disease signature. Among these 71 proteins, 49 were upregulated in both compartments (disease-associated markers) and 22 were downregulated in both compartments (resilience-associated markers). No protein changed in opposite directions between the two compartments. When all 327 proteins significantly altered in at least one compartment were compared, 90% changed in the same direction in cortex and medulla, and their fold changes were correlated (Pearson r = 0.73; Figure 4C). The few exceptions included the ECM proteins asporin (ASPN) and fibrillin-1 (FBN1), which were increased in the cortex but decreased in the medulla. Thus, radiation-associated kidney disease was associated with concordant changes in both compartments. However, dominant responses differed across the compartments, such as upregulatory and fibrotic in the cortex, and metabolic in the medulla.

**Figure 5.**
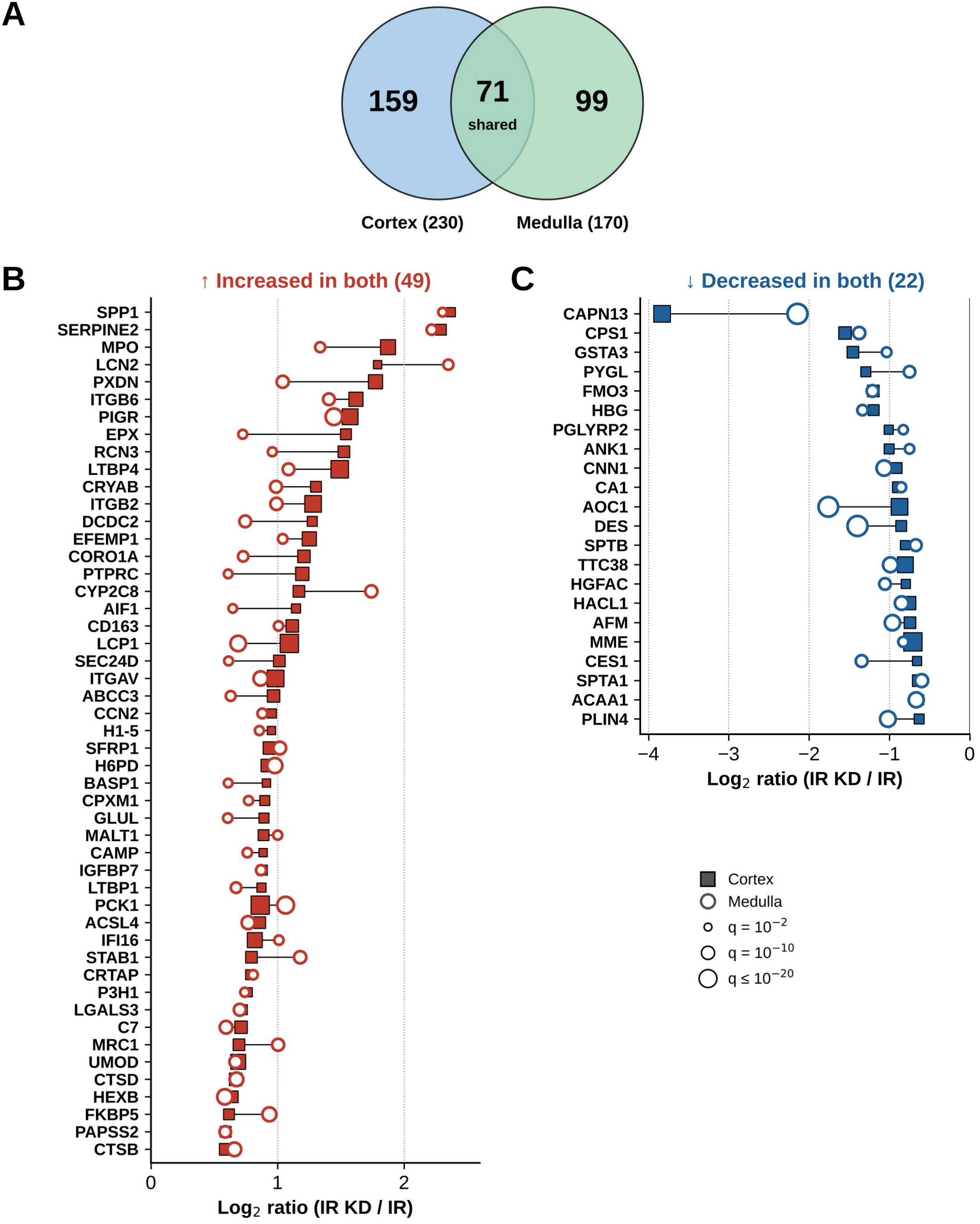
Shared proteins across cortex and medulla define a core disease signature. (A) Venn diagram showing the overlap of significantly altered proteins between cortex (231 total) and medulla (170 total), matched by gene name, with 71 proteins shared. (B, C) Dot plots of the 71 cross-regional proteins showing Log_2_FC in cortex (squares) and medulla (circles) for proteins increased in both compartments (B, n = 49) and decreased in both compartments (C, n = 22). Symbol size reflects statistical significance.

The strongest cross-regional disease-associated markers included SPP1 (Log2FC cortex = +2.37, medulla = +2.30), SERPINE2, LCN2, MPO, CRYAB, LGALS3, and SFRP1. The strongest decreased cross-regional markers were AOC1 (medulla Log2FC = −1.76, q < 10^−19^), CAPN13 (cortex Log2FC = −3.83, medulla Log^2^FC = −2.15), and CPS1 (cortex Log2FC = −1.56, medulla Log2FC = −1.38), all among the most significantly altered proteins in the entire dataset. The complete list of 71 shared proteins with quantitative values for both compartments is provided in Supplementary Table S4. Notably, CAPN13 and CPS1 were higher in IR than in CTL animals in both compartments, whereas their levels in IR KD animals were closer to control values (Supplementary Tables S6 and S7).

### Clinical Kidney Injury Biomarkers in the NHP Kidney Proteome

To relate the tissue proteome to clinical practice, we examined established biomarkers of kidney injury and CKD progression (Figure 6). Among tubular injury markers, IGFBP7 and LCN2 (NGAL) were increased in both compartments of IR KD animals, whereas TIMP2, the second component of the NephroCheck assay (a urine-based assay)^27^, was not significantly changed in our tissue assays. HEXB, a subunit of the urinary injury marker N-acetyl-β-D-glucosaminidase (NAG), was modestly increased in both compartments, and CHI3L1 (YKL-40) was increased in the medulla^36^. Markers associated with fibrosis and CKD progression^37, 38^, including MMP7, TIMP1, SPP1 (osteopontin), VCAM1, and PIGR, were significantly increased in the cortex, and SPP1 and PIGR also in the medulla, while the filtration markers cystatin C (CST3) and β2-microglobulin (B2M) were not significantly altered in kidney tissue. In irradiated animals without kidney disease compared with controls (IR vs CTL), most tubular injury markers were not significantly changed, with the exception of FABP1 in both compartments and CLU in the medulla, whereas the fibrosis markers MMP7 (both compartments), SPP1 (cortex), and TIMP1 (medulla) were already increased (Supplementary Figure S3).

**Figure 6.**
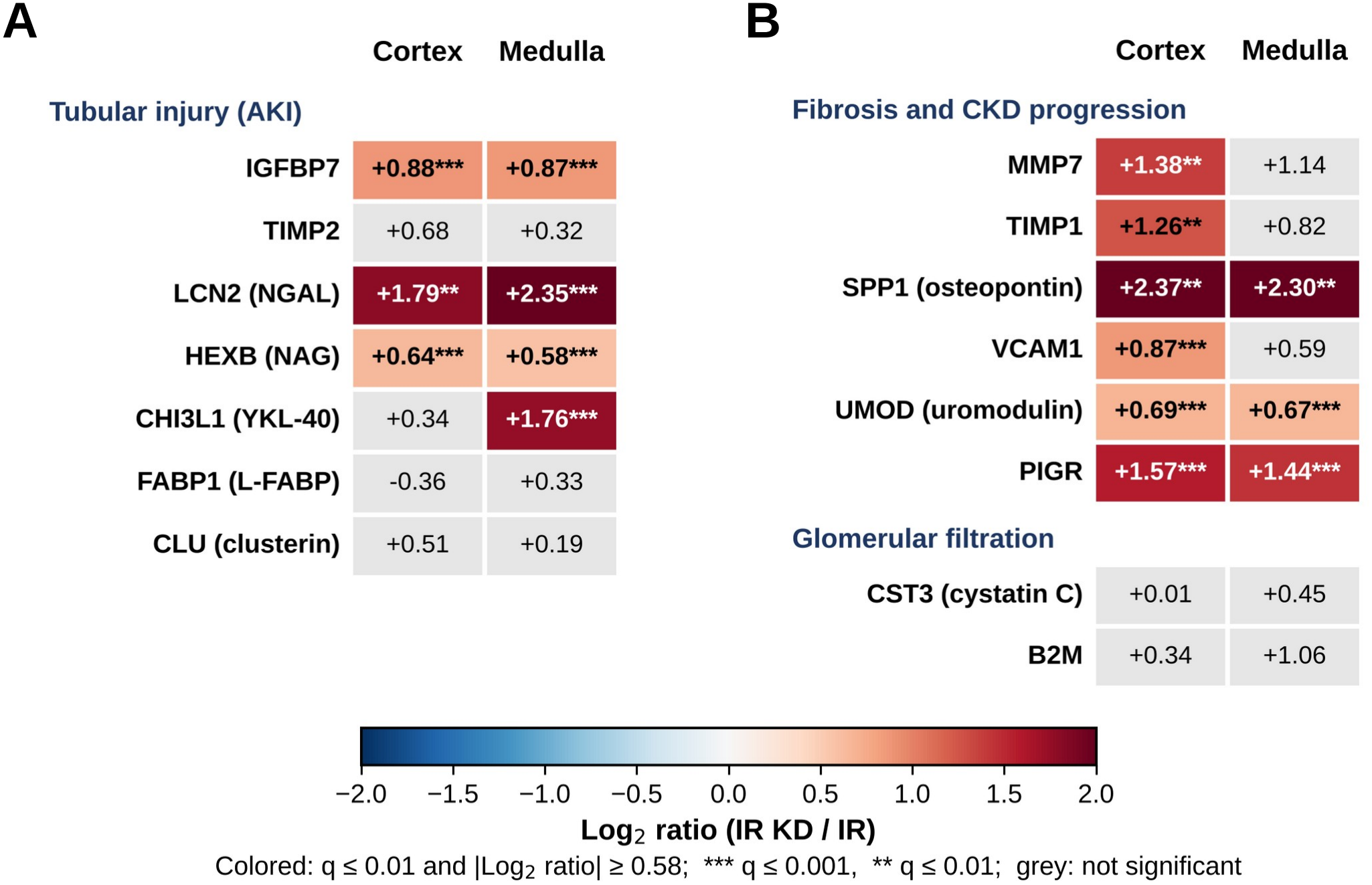
Clinical kidney injury biomarkers in the NHP kidney proteome. Log_2_FC (IR KD / IR) in the renal cortex and medulla for established and emerging biomarkers of (A) tubular injury and (B) fibrosis and CKD progression, and glomerular filtration. Colored cells indicate significance (|Log_2_FC| ≥ 0.58, q ≤ 0.01; ** q ≤ 0.01, *** q ≤ 0.001); grey cells are not significant. NGAL, neutrophil gelatinase-associated lipocalin; NAG, N-acetyl-β-D-glucosaminidase; L-FABP, liver-type fatty acid-binding protein.

### Compartment-Specific Proteins in Cortex and Medulla

Beyond the shared signature, 159 proteins were significantly altered only in the cortex and 99 only in the medulla (Figure 7). The cortex-specific proteins were dominated by ECM and fibrosis proteins (VCAN, POSTN, TNC, TNXB, FN1, LOXL2), myeloid and innate immune proteins (S100A8, S100A9, CTSG, ITGAM, CD14), and the renin-angiotensin system proteins REN and AGT, together with decreased mitochondrial energy metabolism enzymes (ACADM, ATP5F1A, ATP5F1B) and proximal tubule transporters (SLC34A3, SLC2A2, SLC22A12) (Figure 7A). The medulla-specific proteins included the peroxisomal oxidation and amino acid metabolism enzymes described above, a decrease of smooth muscle and vascular proteins (MYH11, ACTA2, SMTN, TPM1, CAVIN1), possibly reflecting changes in the vasa recta and their pericytes, and increased innate immune and lysosomal proteins (CHI3L1, LYZ, CFD, HMOX1, GRN) (Figure 7B).

**Figure 7.**
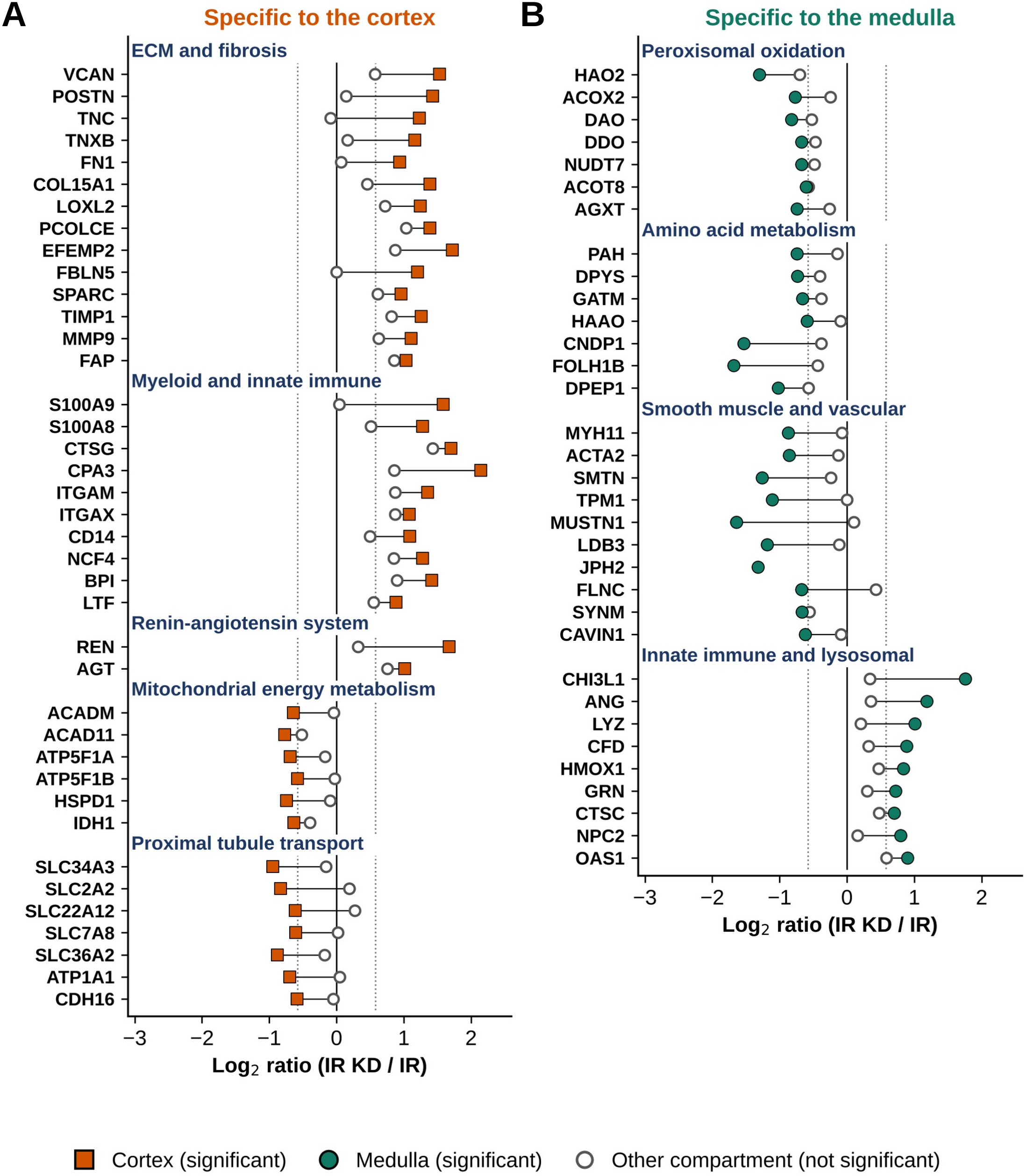
Compartment-specific proteins in kidneys from IR KD animals. Selected proteins significantly altered (IR KD vs IR) only in the renal cortex (A) or only in the renal medulla (B), grouped by biological category. Filled symbols show the Log_2_FC in the compartment with significance; open circles show the Log_2_FC of the same protein in the other compartment (not significant). Dotted lines indicate |Log_2_FC| = 0.58.

## Discussion

In this study, preservation of peroxisomal fatty acid oxidation and amino acid catabolism in the renal medulla was the most prominent molecular signature distinguishing irradiated nonhuman primates that remained kidney-healthy from those that developed kidney disease over a decade after radiation exposure. This observation suggests that, in addition to ECM accumulation and fibrosis, renal metabolism, specifically peroxisomal fatty acid oxidation, differs between kidney outcomes after radiation exposure. The fibrosis and ECM remodeling we observe in IR KD animals could follow metabolic remodeling, precede it, or develop in parallel; the cross-sectional design does not allow the temporal order to be determined (Figure 8).

**Figure 8.**
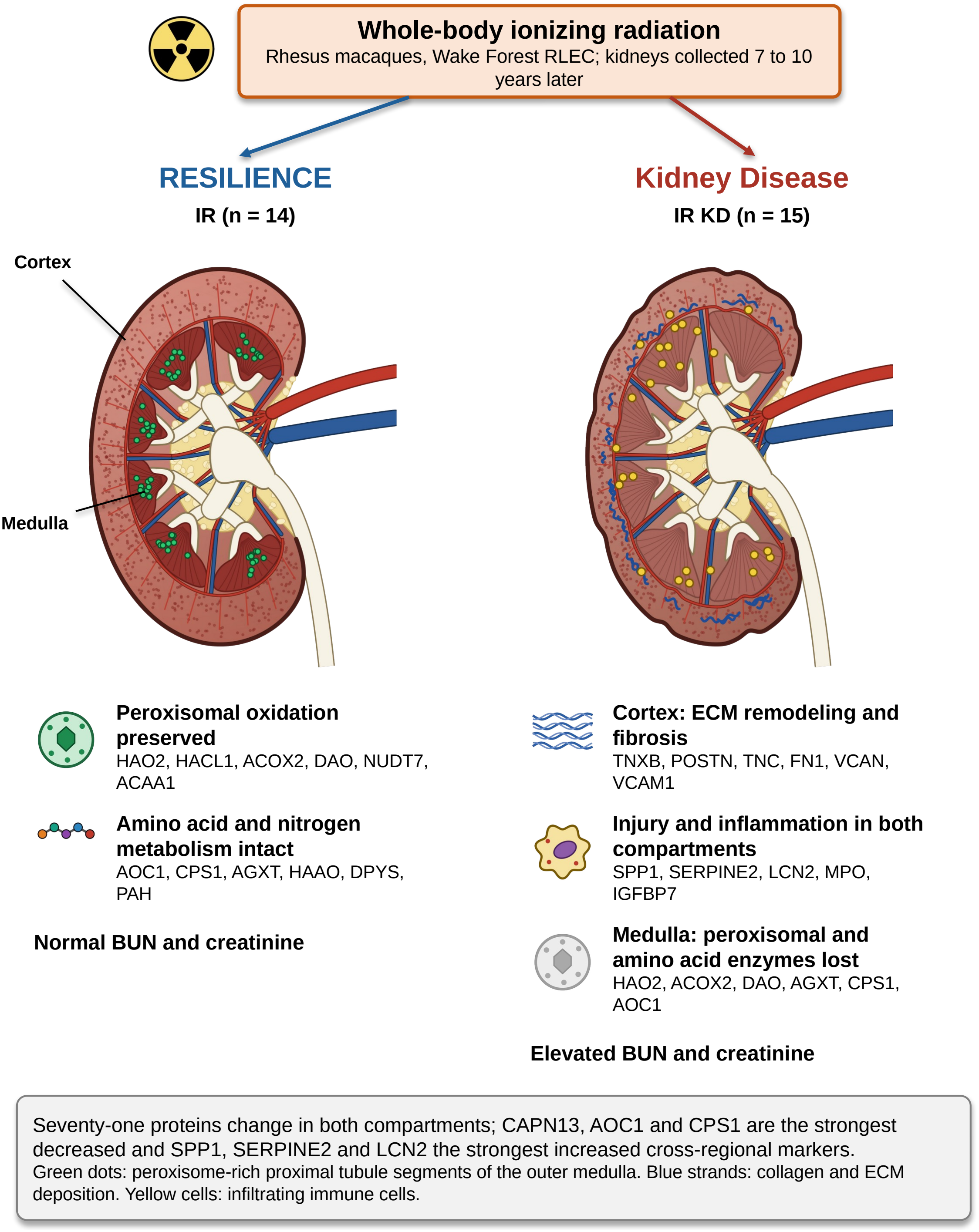
Summary model: molecular signatures of renal resilience and kidney disease. Following whole-body ionizing radiation (6-7 Gy, Wake Forest RLEC), irradiated NHPs stratified into resilient (IR, n = 14) and diseased (IR KD, n = 15) groups 7-10 years post-exposure. Resilient animals preserve peroxisomal proteins, amino acid and nitrogen metabolism, and fatty acid oxidation. IR KD animals show peroxisomal and nitrogen metabolic remodeling and decline in the renal medulla, ECM remodeling and SASP activation in the cortex, and elevated BUN and creatinine. Seventy-one cross-regional proteins define the core disease signature; CAPN13 and AOC1 are the strongest decreased and SPP1, SERPINE2, and LCN2 the strongest increased cross-regional markers.

The peroxisomal resilience signature identified here is consistent with and complementary to recent work from our laboratory demonstrating that pharmacological activation of peroxisomal fatty acid oxidation with octanedioic acid (DC8) protects against metabolic dysfunction and cytoskeletal disruption in murine acute kidney injury^39^ and chronic kidney disease models (unpublished). The DC8 kidney^39^ and liver^20^ studies demonstrated that DC8 drives succinyl-CoA-mediated peroxisomal beta-oxidation and cytoskeletal stabilization in the kidney. In the present NHP data, irradiated animals that remained kidney-healthy had higher medullary levels of peroxisomal proteins than animals that developed kidney disease. Whether maintained peroxisomal function contributes to resilience, or whether the decrease is a consequence of established disease, cannot be determined from these data. Together, these observations across species and injury models support further investigation of peroxisomal fatty acid oxidation in renal resilience. Consistent with this, defective fatty acid oxidation in tubular epithelial cells drives kidney fibrosis^40^, and loss of the peroxisomal β-oxidation enzyme EHHADH is sufficient to cause proximal tubular injury in mice^41^.

The medullary predominance of the peroxisomal signature is noteworthy. In rodent kidney proteomics studies, the kidney is typically analyzed as a whole-organ homogenate due to the small size of the mouse kidney (∼0.2 g), making cortex-medulla dissection impractical. The rhesus macaque kidney (∼30-40 g) is 150 to 200 times larger, enabling clean reproducible dissection of the two compartments as independent proteomics inputs. Had we analyzed whole-kidney tissue from these NHPs, the medullary peroxisomal signal might have been diluted by the cortical proteome, which shows a response dominated by ECM upregulation. In general, the high directional concordance between compartments (Figure 4C) indicates that common kidney-wide disease programs are at stake. Nonetheless, the peroxisomal and amino acid metabolic loss was most pronounced and most significant in the medulla. The compartment-specific resolution afforded by the NHP model was thus important for detecting this signature.

The amino acid catabolism cluster also decreased in IR KD animals provides additional biological context. Decreased abundance of AGXT, the enzyme whose deficiency causes primary hyperoxaluria type 1, could be associated with glyoxylate accumulation, a pathway linked to oxalate nephropathy and tubular injury^24^. Decreased HAAO may relate to kynurenine pathway dysregulation and NAD depletion, which have been reported in acute kidney injury^25^ and age-related renal decline. Decreased CPS1 may indicate altered nitrogen disposal and urea cycle function. Loss of function of these enzymes has well-characterized consequences in human kidney pathology; whether their decreased abundance contributes to radiation-associated kidney disease remains to be tested.

A further hypothesis raised by the medullary predominance of this signature concerns nephron developmental age. Juxtamedullary nephrons, which are formed earliest during nephrogenesis and whose S3 proximal tubule segments terminate at the corticomedullary junction (a known preferential site of ischemic injury) may represent the oldest and most senescence-prone nephron population under chronic stress^42, 43^. We speculate that the peroxisomal decline observed in the medulla of IR KD animals could be related to senescence in this anatomically and developmentally distinct nephron subset, a hypothesis that warrants direct investigation in future studies.

Current clinical prediction of kidney disease risk relies on markers including estimated glomerular filtration rate (eGFR), blood urea nitrogen, and serum creatinine, which have well-documented limitations in sensitivity and specificity for early kidney disease. IGFBP7, significantly elevated in both the cortex and the medulla of IR KD animals in this study, is a validated clinical AKI biomarker measured by the FDA-cleared NephroCheck assay^27^. The present NHP tissue findings also converge with human plasma proteomics of CKD progression: for example, Ramirez Medina et al. identified biglycan (BGN) as a plasma marker of rapid CKD progression in 414 human patients using SWATH-MS^44^, although BGN did not reach significance in the present tissue data. In contrast, LCN2 (NGAL), an established urinary and plasma biomarker of kidney injury^28^, was increased in both compartments of IR KD animals, providing a cross-species convergence on a marker that is detectable in biofluids. Importantly, the peroxisomal proteins that constitute the main resilience-associated signature of the present study are intracellular and would not be expected in plasma proteomic studies, underscoring the complementary value of tissue proteomics for revealing metabolic changes associated with resilience that plasma studies cannot access.

Comparison with non-irradiated animals with kidney disease suggested that radiation-associated kidney disease may differ from kidney disease in non-irradiated animals. Cortical ECM remodeling and innate immune proteins, including POSTN, FN1, TNC, MMP2, S100A9, and MPO, were shared with kidney disease in non-irradiated animals and may represent a common pathway of kidney disease. In contrast, the loss of tubular metabolic, transport, and peroxisomal proteins, most prominently in the medulla, was specific to radiation-associated kidney disease and was not observed in non-irradiated animals with kidney disease. Because the non-irradiated groups comprised fewer animals, these comparisons remain exploratory.

Irradiation itself left a lasting molecular footprint in the kidney that was independent of kidney outcome. The acute-phase proteins LBP and LRG1 and the ketogenic enzyme HMGCS2 were increased in all irradiated animals, whether IR or IR KD, many years after exposure. This is consistent with the persistent, radiation dose-dependent elevation of inflammatory markers such as C-reactive protein and interleukin-6 in atomic bomb survivors decades after exposure^45^, and with the secreted inflammatory proteins that accompany cellular senescence^34^. Because these proteins did not distinguish IR from IR KD animals, they likely reflect a systemic consequence of radiation exposure rather than a feature distinguishing kidney outcomes.

This study has some limitations worth acknowledging. While the irradiated groups provided biological replication (IR KD, n = 15; IR, n = 14), the non-irradiated control groups were relatively small (KD, n = 5; CTL, n = 4). The analysis therefore focused primarily on the irradiated cohorts, which also aligned with the primary study aim of investigating resilience. Additional limitations were that animals were disproportionately male and that we only obtained single molecular measurements at the time of death, which prevented the establishment of a temporal order of molecular events or causal relationships. As a cross-sectional study, the observed proteomic differences between IR KD and IR animals could reflect consequences of established disease rather than pre-existing differences. Kidney disease was defined clinically by imaging or serum markers, so the IR KD group may include animals with different disease etiologies and severities. The findings are based on protein abundance and were not validated by functional measurements of peroxisomal activity. Global tissue proteomics cannot distinguish changes in protein abundance from changes in cellular composition; for example, the depletion of peroxisomal enzymes in the medulla could in part reflect loss of peroxisome-rich proximal tubule cells rather than a cell-intrinsic metabolic change, and future spatial proteomics or single-cell studies will be needed to resolve this. Despite these limitations, the peroxisomal and nitrogen metabolic changes were statistically significant and consistent across multiple proteins of the same pathways. Validation in independent cohorts, functional studies, and longitudinal biofluid sampling will be needed to determine whether these changes precede kidney disease. However, this is one of the first deep molecular (proteomic) profiling studies of NHP cohorts in the context of irradiation, kidney diseases and resilience.

In conclusion, this study identifies peroxisomal fatty acid oxidation and amino acid catabolism in the renal medulla as the most prominent molecular signature associated with radiation-associated kidney disease in nonhuman primates (Figure 8). The fibrosis, SASP activation, and ECM remodeling observed in IR KD animals may be related to this metabolic loss of capacity, although their temporal order cannot be determined from cross-sectional data. The NHP model, with its unique anatomical scale enabling cortex-medulla separation, provides a window into compartment-specific kidney biology that is difficult to achieve in rodent studies. These findings suggest peroxisomal metabolism as a candidate pathway for further investigation and provide a basis for future biomarker studies in radiation nephropathy.

## Materials and Methods

### Sex as a Biological Variable

The cohort included 35 male and 3 female rhesus macaques, reflecting the predominant use of male animals during the early years of the RLEC. Because of the small number of females, sex was not analyzed as a biological variable, and it remains unknown whether the findings apply equally to female animals.

### Reagents

HPLC grade acetonitrile and water were procured from Burdick & Jackson (Muskegon, MI). Sigma-Aldrich (St. Louis, MO) supplied the methanol, urea, triethylammonium bicarbonate buffer (TEAB), dithiothreitol (DTT), iodoacetamide (IAA), phosphoric acid, formic acid, trichostatin A (TSA), nicotinamide adenine dinucleotide (NAD), sodium chloride, and sodium dodecyl sulfate (SDS). Protease/phosphatase inhibitor cocktail (PIC) was obtained from Thermo Fisher Scientific (Waltham, MA). The HLB 10 mg Oasis SPE cartridges used for desalting were purchased from Waters (Milford, MA), while sequencing grade trypsin was acquired from Promega (Madison, WI). Indexed Retention Time (iRT) peptides were sourced from Biognosys (Schlieren, Switzerland). Evosep tips were procured from Evosep Biosystems (Odense, Denmark).

### Sample Cohort

This cohort of NHPs includes a total of 38 rhesus macaques (3 female), including 29 animals exposed to radiation and 19 animals with kidney disease. All procedures involving animals at WFUSM were conducted in accordance with all applicable animal welfare regulations, with approval of the WFUSM Institutional Animal Care and Use Committee; WFUSM is accredited by the Association for the Assessment and Accreditation of Laboratory Animal Care (AAALAC). Euthanasia was performed in accordance with the guidelines of the American Veterinary Medical Association (2020). The distribution of animals across the four groups (IR KD, IR, KD, and control) and associated relevant measures can be seen in Table 1. The NHPs with kidney disease were selected on the basis of a clinical diagnosis from greater than 50% loss of renal volume on imaging, or elevated levels of blood urea nitrogen (BUN, greater than 30 mg/dL), and/or creatinine (greater than 1.1 mg/dL). Animals were selected to balance the ages as closely as possible within exposures. However, non-irradiated animals tend to live longer across the whole cohort, making matching between irradiated and non-irradiated animals impossible. The sample cohort is disproportionately male, reflecting the bias during the early years of the RLEC toward the use of male NHPs in radiation research. Kidney cortex and medulla samples were collected during necropsy, snap frozen in liquid nitrogen, and stored at −80°C until thawing for protein extraction. Biological replicates available for this study were: Irradiated with Kidney Disease (IR KD, n = 15), Irradiated without Kidney Disease (IR, n = 14), Non-irradiated with Kidney Disease (KD, n = 5), and Control (CTL, n = 4) for matched cortex and medulla tissue. Medulla data from one IR animal and one KD animal were not included in the medulla analysis (medulla: IR, n = 13; KD, n = 4).

### Tissue Homogenization

TissueLyzer blocks were chilled in a −20°C freezer for one hour, during which beads were cleaned with HPLC grade water and methanol, then dried. The Lysis Buffer, consisting of 8 M Urea, 200 mM TEAB (pH 8.5), 1 μM TSA, 3 mM NAD, 75 mM NaCl, 1X PIC protease/phosphatase inhibitor cocktail, and 5% SDS in HPLC-grade water, was prepared simultaneously. Approximately 40 mg of tissue was weighed into a 2.0 mL Safe-Lock Eppendorf tube on ice, mixed with a metal bead, and resuspended in 500 μL of cold Lysis Buffer. The tissue was homogenized on the TissueLyzer at 25 Hz for 1 min 50 s, centrifuged briefly, and the process was repeated. An additional 500 μL of Lysis Buffer was added for a second round of homogenization. Both supernatant aliquots were combined and centrifuged at 15,700 x g for 15 min at 4°C. Protein concentration was determined using a BCA Protein Assay.

### Proteolytic Digestion

Aliquots of 100 μg tissue lysate were diluted to 125 μL with HPLC grade water. Next, 160 μL of 10% SDS was added followed by incubation at 90°C for 10 minutes. The sample was adjusted to 50 mM TEAB, then reduced with 250 mM DTT at 56°C for 10 minutes. After cooling, alkylation was performed with 250 mM iodoacetamide at room temperature in the dark for 30 minutes. The sample was acidified with 12% phosphoric acid and loaded onto S-Trap mini spin columns (Protifi) with S-Trap buffer. Proteins underwent trypsin digestion at a 1:25 enzyme:protein ratio, incubated 1 hour at 47°C followed by overnight digestion at 37°C. Tryptic peptides were eluted, dried, desalted using 10 mg HLB Oasis Cartridges (Waters), dried again, and resuspended in 0.2% formic acid at 1 μg/μL. Each sample was spiked with indexed Retention Time Standards (iRT, Biognosys)^46^.

### Mass Spectrometric Analysis — diaPASEF

Samples (400 ng) were loaded onto EvoTips Pure (Evosep, Odense, Denmark). LC-MS/MS analyses were performed on an Evosep One system coupled to a timsTOF HT mass spectrometer (Bruker, Bremen, Germany). Peptides were eluted on a PepSep C^18^ analytical column (150 μm x 15 cm, 1.5 μm particle size; Bruker) using the 30 SPD method (44-minute gradient, 500 nL/min). Source parameters: capillary voltage 1600 V, dry gas 3 L/min, dry temperature 180°C. Each sample was acquired in diaPASEF mode^22^ with 1 survey TIMS MS1 scan and 24 dia-PASEF MS/MS scans per 2.03-s cycle. Ion mobility ranged from 1/K^0^ = 0.85–1.30 Vs/cm^2^ with mass range m/z 100–1700. The dia-PASEF scheme was defined as 63 x 15 Th isolation windows from m/z 305.9 to 1,250.9 (Supplementary Table S5).

### Data Processing and Database Searches

All data files were analyzed using Spectronaut version 21 (Biognosys) with directDIA search^23^. The search was conducted against the *Macaca mulatta* proteome (UniProt reference proteome UP000006718, Mmul_10 assembly, one protein sequence per gene, 21,893 entries, downloaded 4/19/2026). More than 96% of the 7,726 cortical and 7,475 medullary protein groups carry gene name annotations, reflecting the greater than 93% genome sequence identity^47^ between *M. mulatta* and *H. sapiens* proteomes, enabling direct functional interpretation of the NHP proteome in the context of human kidney disease biology. Trypsin/P was specified as the digestion enzyme with up to two missed cleavages. Methionine oxidation and protein N-terminus acetylation were dynamic modifications; carbamidomethylation of cysteine was a static modification. Protein identification required at least two unique peptides at 1% q-value cutoff. Protein quantification was based on peak areas of XICs of 3–6 MS2 fragment ions with automatic normalization. Relative protein abundance changes were compared using the Storey method with unpaired t-tests and p-values corrected for multiple testing^48^. A significance threshold of |Log2(Fold Change)| ≥ 0.58 and q-value ≤ 0.01 was used for all pairwise comparisons. For the non-irradiated groups (KD and CTL), fewer animals were available; comparisons involving these groups are therefore provided as supplementary (exploratory) information only and are not interpreted in depth. For PLS-DA, protein quantities from repeated injections were averaged per animal. Proteins significantly altered in both compartments were identified by matching gene names between the separately searched cortex and medulla datasets. Proteins significantly altered in the same direction in both IR KD vs IR and KD vs CTL within the same compartment were defined as the common disease signature (Supplementary Table S8). Proteins significant only in IR KD vs IR or only in KD vs CTL were listed separately (Supplementary Table S8). Data visualization and figure generation were assisted using Claude (Opus 5.5, Anthropic, 2026).

### Statistics

Differential protein abundance was assessed in Spectronaut using unpaired t-tests, with p-values corrected for multiple testing using the Storey method to obtain q-values. Proteins with |Log2(Fold Change)| ≥ 0.58 and q ≤ 0.01 were considered significantly altered. The primary comparison was IR KD versus IR; comparisons involving the non-irradiated groups (KD and CTL) are reported as exploratory. Group sizes for each compartment are given in the Sample Cohort section.

### Study Approval

All procedures involving animals at WFUSM were conducted in accordance with all applicable animal welfare regulations, with approval of the WFUSM Institutional Animal Care and Use Committee; WFUSM is accredited by the Association for the Assessment and Accreditation of Laboratory Animal Care. Euthanasia was performed in accordance with the guidelines of the American Veterinary Medical Association (2020).

### Data Availability

Raw data and complete MS data sets have been uploaded to the Mass Spectrometry Interactive Virtual Environment (MassIVE) repository, developed by the Center for Computational Mass Spectrometry at the University of California San Diego (UCSD), and can be downloaded using the following link: https://massive.ucsd.edu/ProteoSAFe/private-dataset.jsp?task=1bf3a329dd0e4da5998497e35f04aef9 with the identifier MSV000104205 (ProteomeXchange: PXD088291). Username: MSV000104205_reviewer; Password: winter).

## Acknowledgements

The authors acknowledge the very generous collaborative support of Bruker for the timsTOF HT and Evosep One HPLC system at the Buck Institute.

## Author Contributions

BS, JNJ and EEQ contributed to study design; BS, JNJ, EEQ and SK secured funding; BS supervised the proteomic experiments and data interpretation, JMC and GS oversaw the animal collection of the NHP RLEC and also contributed to study design. JBB and CDK performed tissue preparations and acquired MS data and performed data processing. BS, SSL and EG contributed to biological interpretation of the kidney biology. BS wrote the first draft of the manuscript, all other authors edited and revised the manuscript.

## AI Disclosure

Claude (Anthropic, (Opus 5.5)) was used to assist with generating figure panels. The authors reviewed and verified all output and take full responsibility for the content of this publication.

## Supplementary Figure Legends

### Supplementary Tables

**Table SS1.** Clinical and pathological measures for all 38 animals.

**Table SS2.** Proteomics data for the renal cortex: identified protein groups and the IR KD vs IR comparison.

**Table SS3.** Proteomics data for the renal medulla: identified protein groups and the IR KD vs IR comparison.

**Table SS4.** The 71 proteins shared across cortex and medulla with quantitative values for both compartments.

**Table SS5.** diaPASEF isolation scheme (63 x 15 Th windows, m/z 305.9 to 1,250.9).

**Table SS6**. Additional pairwise comparisons for the renal cortex (IR KD vs KD, IR KD vs CTL, IR vs CTL, KD vs CTL, and KD vs IR).

**Table SS7**. Additional pairwise comparisons for the renal medulla (IR KD vs KD, IR KD vs CTL, IR vs CTL, KD vs CTL, and KD vs IR).

**Table SS8.** Overlap between IR KD vs IR and KD vs CTL: proteins significant in both comparisons (A, cortex; B, medulla), only in IR KD vs IR (C, cortex; D, medulla), and only in KD vs CTL (E, cortex; F, medulla).

---

**Supplementary Figure S1.**
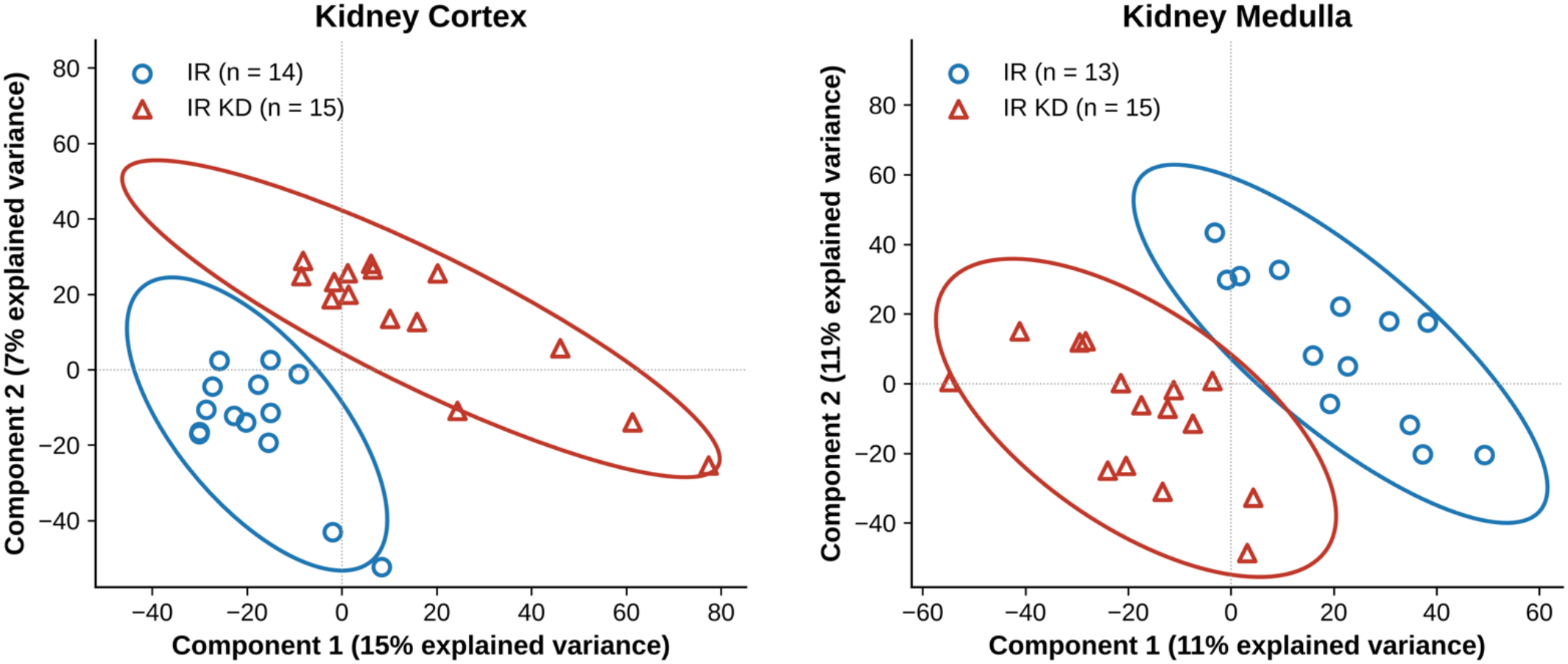
Partial least squares discriminant analysis (PLS-DA) of IR KD and IR animals. PLS-DA score plots of the renal cortex (left; IR, n = 14; IR KD, n = 15) and renal medulla (right; IR, n = 13; IR KD, n = 15) proteomes. Protein quantities were averaged per animal, log2-transformed, filtered for proteins quantified in at least 70% of animals, and autoscaled. Percentages indicate explained variance of each component; ellipses indicate 95% confidence regions.

**Supplementary Figure S2.**
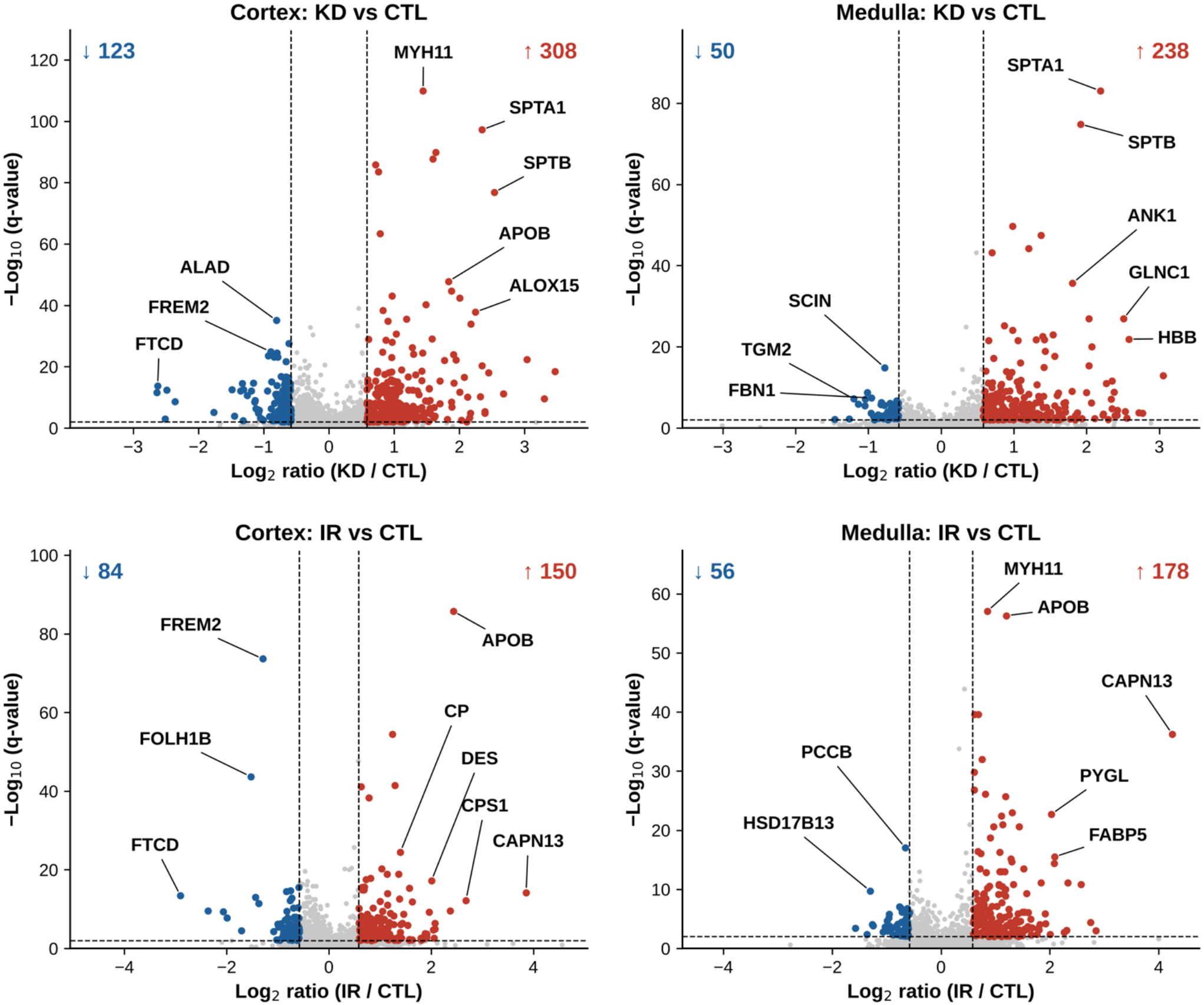
Volcano plots for the comparisons with non-irradiated control animals. Four volcano plots for KD vs CTL (top) and IR vs CTL (bottom) in cortex (left) and medulla (right); the primary comparison (IR KD vs IR) is shown in Figure 2. Numbers of significantly regulated proteins are indicated, and selected proteins are labeled. The non-irradiated groups comprised few animals (KD, n = 5; CTL, n = 4), and these comparisons are exploratory. Full data in Supplementary Tables S6 and S7.

**Supplementary Figure S3.**
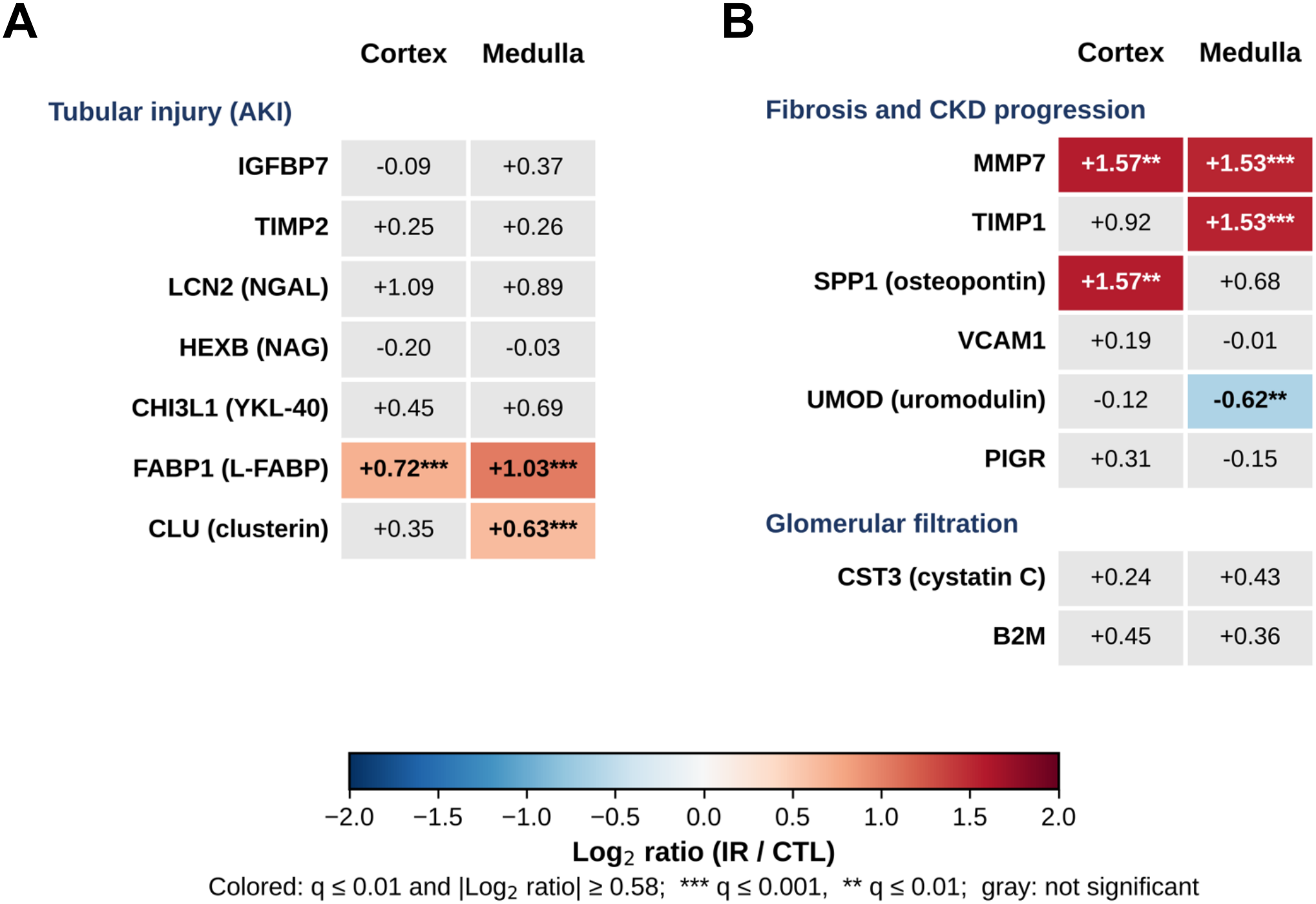
Established kidney injury biomarkers in IR compared with CTL animals. Log₂FC (IR / CTL) in the renal cortex and medulla for the same biomarkers of (A) tubular injury and (B) fibrosis and CKD progression, and glomerular filtration as shown in Figure 6, using the same color scale. Colored cells indicate significance (|Log₂FC| ≥ 0.58, q ≤ 0.01; ** q ≤ 0.01, *** q ≤ 0.001); gray cells are not significant. Full data in Supplementary Tables S6 and S7.

**Supplementary Figure S4.**
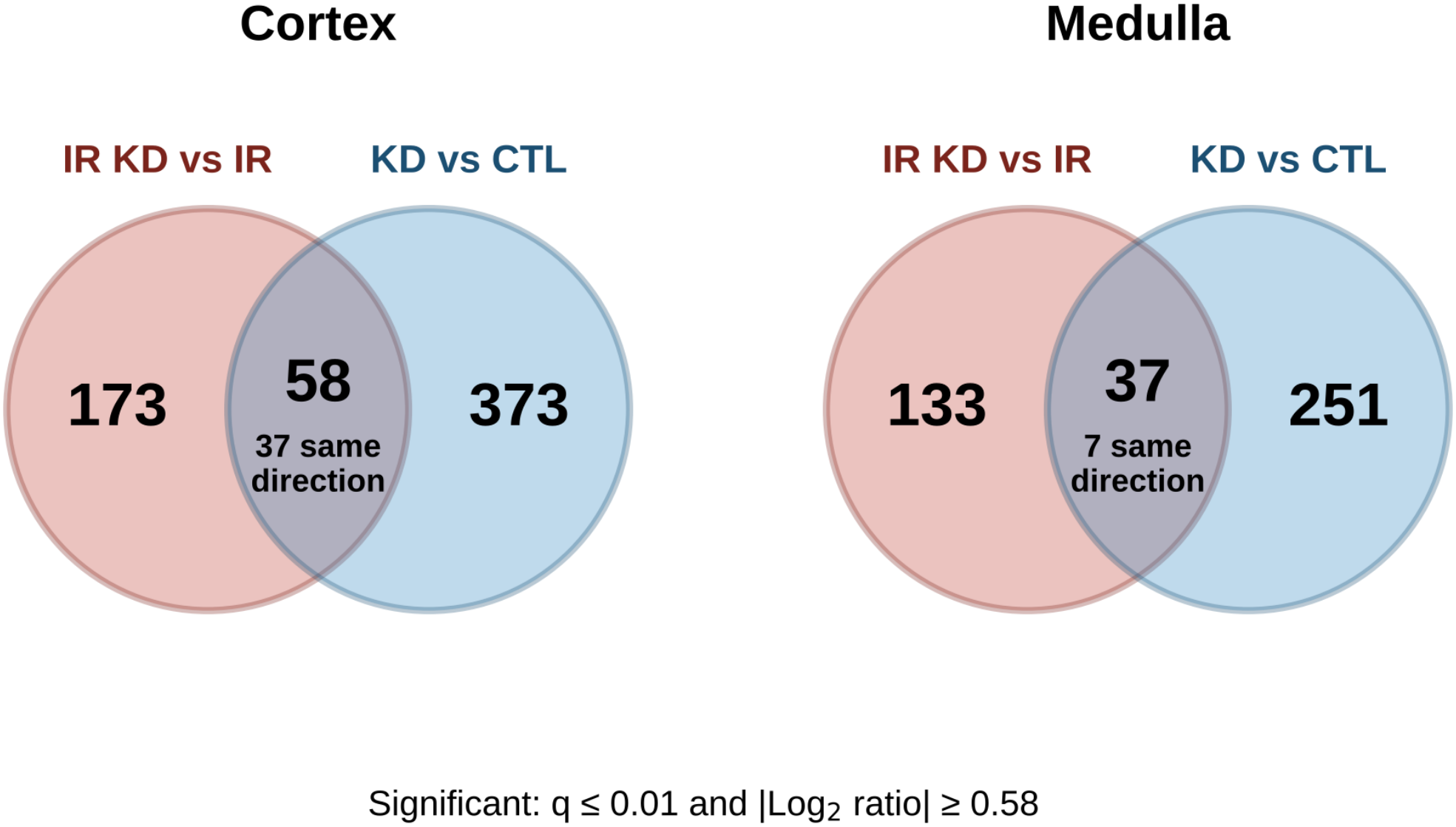
Overlap between kidney disease in irradiated and non-irradiated animals. Venn diagrams of proteins significantly altered in IR KD vs IR and in KD vs CTL in the renal cortex (left) and medulla (right) (|Log₂FC| ≥ 0.58, q ≤ 0.01). The overlap indicates proteins significant in both comparisons and the number altered in the same direction. The non-irradiated groups comprised few animals (KD, n = 5; CTL, n = 4), and this comparison is exploratory. Full data in Supplementary Table S8.

**Supplementary Figure S5.**
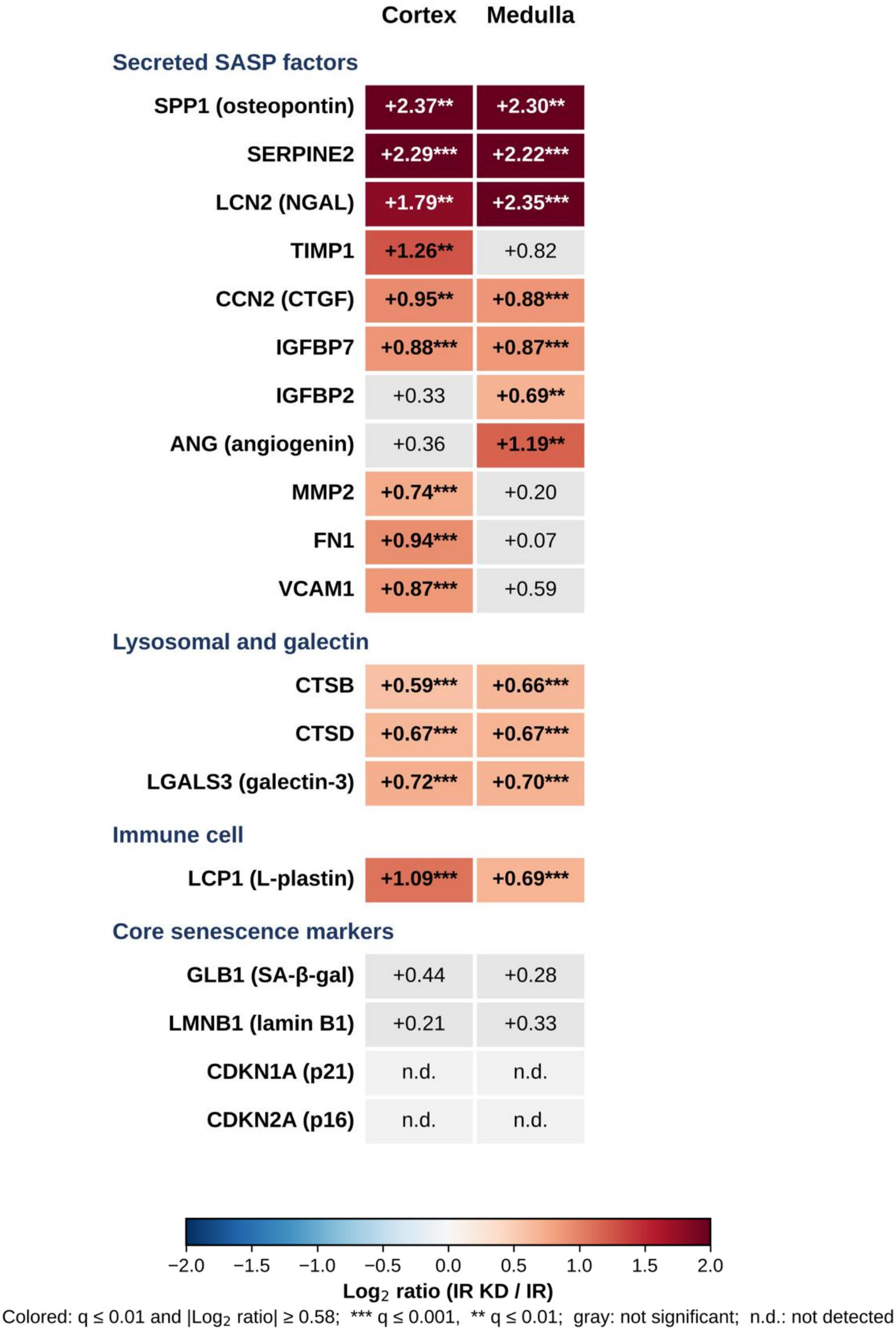
Senescence-associated proteins in IR KD compared with IR animals. Log₂FC (IR KD / IR) in the renal cortex and medulla for proteins of a curated senescence and SASP panel (117 proteins compiled from the SASP Atlas and the SenMayo gene set; 72 detected) that were significantly altered in at least one compartment, grouped as secreted SASP factors, lysosomal proteins and galectin-3, and immune cell proteins, together with core senescence markers. Colored cells indicate significance (|Log₂FC| ≥ 0.58, q ≤ 0.01; ** q ≤ 0.01, *** q ≤ 0.001); gray cells are not significant; n.d., not detected.

