## Supplementary material for "Kidney Proteome Changes Associated with Late Radiation Effects and Kidney Disease in Nonhuman Primates": Suppl TAble 4

**Supplementary Table S4.** Proteins significantly altered in both the renal cortex and medulla (IR KD vs IR, Macaca mulatta). Proteins were matched between the separately searched cortex and medulla datasets by gene name. Significance threshold: q-value ≤ 0.01 and |Log2 ratio| ≥ 0.58. Sorted by cortex Log2 ratio. No protein changed in opposite directions between compartments.

| **Gene** | **Protein description** | **Cortex Log2FC** | **Cortex q-value** | **Medulla Log2FC** | **Medulla q-value** |
| --- | --- | --- | --- | --- | --- |
| **Increased in IR KD in both compartments (susceptibility, n = 49)** | | | | | |
| **SPP1** | Osteopontin isoform a | +2.37 | 1.1e-03 | +2.30 | 7.3e-03 |
| **SERPINE2** | Glia-derived nexin | +2.29 | 6.4e-05 | +2.22 | 1.7e-04 |
| **MPO** | Myeloperoxidase | +1.87 | 6.9e-11 | +1.34 | 3.2e-04 |
| **LCN2** | Lipocalin 2 | +1.79 | 8.6e-03 | +2.35 | 2.1e-04 |
| **PXDN** | Peroxidasin | +1.77 | 9.7e-10 | +1.04 | 9.3e-07 |
| **ITGB6** | Integrin beta | +1.62 | 1.4e-09 | +1.41 | 3.0e-06 |
| **PIGR** | Polymeric immunoglobulin receptor | +1.57 | 4.0e-13 | +1.44 | 7.2e-14 |
| **EPX** | Eosinophil peroxidase | +1.54 | 4.6e-05 | +0.72 | 4.2e-03 |
| **RCN3** | Reticulocalbin-3 | +1.52 | 3.8e-06 | +0.96 | 4.1e-03 |
| **LTBP4** | Latent-transforming growth factor beta-binding protein 4 | +1.49 | 2.2e-16 | +1.08 | 2.6e-06 |
| **CRYAB** | Alpha-crystallin B chain | +1.30 | 9.7e-05 | +0.99 | 1.9e-06 |
| **ITGB2** | Integrin beta | +1.28 | 1.2e-14 | +0.99 | 5.1e-07 |
| **DCDC2** | Doublecortin domain-containing protein 2 | +1.27 | 2.5e-04 | +0.74 | 2.5e-06 |
| **EFEMP1** | EGF-containing fibulin-like extracellular matrix protein 1 | +1.25 | 1.8e-10 | +1.04 | 1.1e-03 |
| **CORO1A** | Coronin | +1.21 | 2.4e-07 | +0.73 | 1.2e-04 |
| **PTPRC** | Receptor-type tyrosine-protein phosphatase C | +1.20 | 3.1e-08 | +0.61 | 7.7e-03 |
| **CYP2C8** | Cytochrome P450 family 2 subfamily C member 8 | +1.17 | 4.8e-06 | +1.74 | 8.5e-07 |
| **AIF1** | Allograft inflammatory factor 1 | +1.15 | 2.1e-03 | +0.64 | 9.7e-03 |
| **CD163** | Scavenger receptor cysteine-rich type 1 protein M130 | +1.11 | 4.6e-07 | +1.01 | 1.6e-03 |
| **LCP1** | Lymphocyte cytosolic protein 1 | +1.09 | 6.8e-17 | +0.69 | 6.6e-12 |
| **SEC24D** | SEC24 homolog D, COPII coat complex component | +1.01 | 1.7e-06 | +0.61 | 5.3e-03 |
| **ITGAV** | Integrin alpha-V | +0.98 | 9.3e-15 | +0.86 | 5.4e-10 |
| **ABCC3** | ABC-type glutathione-S-conjugate transporter | +0.97 | 2.7e-07 | +0.63 | 4.6e-04 |
| **CCN2** | CCN family member 2 | +0.95 | 2.4e-03 | +0.88 | 5.4e-04 |
| **H1-5** | H1.5 linker histone, cluster member | +0.95 | 6.0e-03 | +0.86 | 3.4e-03 |
| **SFRP1** | Secreted frizzled-related protein 1 | +0.93 | 3.0e-07 | +1.02 | 1.3e-07 |
| **H6PD** | GDH/6PGL endoplasmic bifunctional protein | +0.92 | 1.2e-07 | +0.98 | 2.5e-11 |
| **BASP1** | Brain abundant membrane attached signal protein 1 | +0.91 | 8.9e-03 | +0.61 | 9.7e-03 |
| **CPXM1** | Probable carboxypeptidase X1 | +0.90 | 1.4e-04 | +0.77 | 2.7e-03 |
| **GLUL** | Glutamine synthetase | +0.89 | 5.2e-04 | +0.61 | 1.7e-03 |
| **MALT1** | Paracaspase | +0.89 | 5.7e-05 | +1.00 | 3.0e-03 |
| **CAMP** | Cathelicidin antimicrobial peptide | +0.88 | 6.2e-03 | +0.76 | 1.4e-03 |
| **IGFBP7** | Insulin-like growth factor-binding protein 7 | +0.88 | 5.3e-04 | +0.87 | 3.2e-04 |
| **LTBP1** | Latent transforming growth factor beta binding protein 1 | +0.87 | 1.3e-03 | +0.67 | 7.5e-05 |
| **PCK1** | Phosphoenolpyruvate carboxykinase, cytosolic [GTP] | +0.86 | 3.3e-17 | +1.06 | 4.3e-14 |
| **ACSL4** | long-chain-fatty-acid--CoA ligase | +0.86 | 1.7e-06 | +0.77 | 3.9e-08 |
| **IFI16** | Gamma-interferon-inducible protein 16 isoform 2 | +0.82 | 1.6e-10 | +1.01 | 1.7e-03 |
| **STAB1** | Stabilin-1 | +0.79 | 9.3e-07 | +1.18 | 4.6e-07 |
| **CRTAP** | Cartilage-associated protein | +0.79 | 4.8e-04 | +0.80 | 1.6e-03 |
| **P3H1** | procollagen-proline 3-dioxygenase | +0.76 | 5.1e-03 | +0.74 | 2.7e-03 |
| **LGALS3** | Galectin | +0.72 | 7.4e-04 | +0.70 | 1.4e-06 |
| **C7** | Complement component C7 | +0.71 | 1.5e-07 | +0.59 | 1.2e-07 |
| **MRC1** | Macrophage mannose receptor 1 | +0.70 | 2.3e-06 | +1.00 | 1.0e-06 |
| **UMOD** | Uromodulin | +0.69 | 1.1e-11 | +0.67 | 2.6e-07 |
| **CTSD** | Cathepsin D | +0.67 | 4.0e-07 | +0.67 | 5.3e-09 |
| **HEXB** | Beta-hexosaminidase | +0.64 | 3.2e-06 | +0.58 | 1.3e-11 |
| **FKBP5** | peptidylprolyl isomerase | +0.62 | 2.3e-05 | +0.93 | 1.7e-09 |
| **PAPSS2** | 3'-phosphoadenosine 5'-phosphosulfate synthase 2 | +0.59 | 1.5e-05 | +0.59 | 5.8e-06 |
| **CTSB** | Cathepsin B | +0.59 | 2.6e-06 | +0.66 | 4.6e-09 |
| **Decreased in IR KD in both compartments (resilience, n = 22)** | | | | | |
| **CAPN13** | Calpain-13 | -3.83 | 1.3e-14 | -2.15 | 1.1e-22 |
| **CPS1** | Carbamoyl-phosphate synthase [ammonia], mitochondrial | -1.56 | 2.0e-07 | -1.38 | 5.3e-07 |
| **GSTA3** | Glutathione S-transferase | -1.46 | 3.1e-06 | -1.04 | 7.7e-04 |
| **PYGL** | Alpha-1,4 glucan phosphorylase | -1.29 | 4.0e-04 | -0.75 | 5.2e-06 |
| **FMO3** | Dimethylaniline monooxygenase [N-oxide-forming] 3 | -1.20 | 1.1e-06 | -1.21 | 2.9e-06 |
| **HBG** | Hemoglobin subunit gamma | -1.20 | 1.6e-05 | -1.34 | 1.1e-04 |
| **PGLYRP2** | Peptidoglycan recognition protein 2 | -1.01 | 5.7e-03 | -0.83 | 2.4e-03 |
| **ANK1** | Ankyrin-1 | -1.00 | 1.6e-04 | -0.75 | 1.2e-03 |
| **CNN1** | Calponin | -0.91 | 1.8e-05 | -1.07 | 1.3e-11 |
| **CA1** | Carbonic anhydrase | -0.89 | 3.7e-05 | -0.85 | 3.5e-04 |
| **AOC1** | Amine oxidase | -0.88 | 1.5e-14 | -1.76 | 5.9e-20 |
| **DES** | Desmin | -0.86 | 7.8e-05 | -1.40 | 1.1e-22 |
| **SPTB** | Spectrin beta chain | -0.81 | 2.3e-03 | -0.67 | 2.7e-06 |
| **TTC38** | Tetratricopeptide repeat protein 38 | -0.80 | 1.2e-12 | -0.99 | 7.9e-11 |
| **HGFAC** | Hepatocyte growth factor activator serine protease | -0.80 | 3.1e-03 | -1.05 | 4.6e-06 |
| **HACL1** | 2-hydroxyacyl-CoA lyase 1 | -0.76 | 4.5e-09 | -0.85 | 7.0e-09 |
| **AFM** | Afamin | -0.74 | 1.8e-06 | -0.96 | 1.3e-11 |
| **MME** | Neprilysin | -0.71 | 6.6e-18 | -0.83 | 2.3e-04 |
| **CES1** | Carboxylic ester hydrolase | -0.66 | 1.4e-03 | -1.35 | 1.9e-06 |
| **SPTA1** | Spectrin alpha chain, erythrocytic 1 | -0.64 | 1.9e-06 | -0.60 | 5.6e-08 |
| **ACAA1** | Acetyl-CoA acyltransferase 1 | -0.63 | 1.4e-04 | -0.67 | 4.1e-11 |
| **PLIN4** | Perilipin 4 | -0.63 | 7.7e-04 | -1.02 | 3.9e-12 |
